# Higher-Order Graph Representation and Graph-Colouring-Based Sparse Stiffness Reconstruction for a Dragonfly-Inspired Architected Wing Lattice

**DOI:** 10.64898/2026.12.07.772061

**Authors:** Akshansh Mishra

**Affiliations:** Computational Materials Research Group, Augmented Intelligence (AI) Fab Lab, India; School of Industrial and Information Engineering, Politecnico di Milano, Milan, Italy

**Keywords:** architected materials, insect wing, dragonfly, hypergraph, graph colouring, sparse Hessian, finite differences, LAMMPS, modal analysis

## Abstract

Insect wings are natural architected materials whose deformation in flight follows passively from the arrangement of veins and membrane. Bonded-particle codes such as LAMMPS describe such lattices directly, as lists of bonds, angles and dihedrals, but they provide forces and not the stiffness matrix that a linear structural analysis needs. We represent a dragonfly-forewing lattice as a hypergraph whose hyperedges of order two, three and four are its bonds, angles and dihedrals, and show that the clique expansion of this hypergraph fixes the block-sparsity of the stiffness matrix. A distance-2 colouring of the resulting interaction graph identifies nodes that can be perturbed together, so that the full sparse stiffness matrix is reconstructed from 6*C* instead of 6*N* LAMMPS force evaluations, where *C* is the number of colours. For a three-dimensional, corrugated forewing lattice of 7694 nodes built from published morphology, 27 colours suffice, a 285-fold reduction; the colour count stays at 28 when the mesh is refined to 29,187 nodes, and the coloured matrix is identical to the one obtained by perturbing one node at a time. The matrix is used for static, modal and quasi-static flapping analyses with stresses recovered in LAMMPS. The model wing has a spanwise-to-chordwise stiffness ratio of 23 and a first bending frequency of 127.6 Hz, four times the wingbeat frequency, and deflects by 1.21 mm at the stroke reversal. Removing the corrugation lowers the spanwise stiffness 13.5-fold and brings the first mode down to the wingbeat frequency; the stresses are highest at the root, where ridge and valley veins act as the flanges of a deep folded beam, and resilin joints change the global response by about 1 %. The approach turns any bonded LAMMPS model into a source of exact-pattern sparse stiffness matrices without deriving Hessians.

## 1 Introduction

Architected materials take their mechanical properties as much from the arrangement and connectivity of their members as from the material those members are made of [1, 2]. Stiffness, strength, anisotropy and even the sign of Poisson’s ratio can be set by the geometry of a lattice, and flexible mechanical metamaterials exploit the same principle to obtain responses that no homogeneous solid shows [3]. Because the behaviour is carried by a discrete network of members and joints, such materials are naturally described by discrete, lattice-type models in which nodes interact through springs, beams or plates [4]. The question of whether a network of bars is rigid at all, and how its stiffness follows from the way the bars are connected, goes back to Maxwell [5].

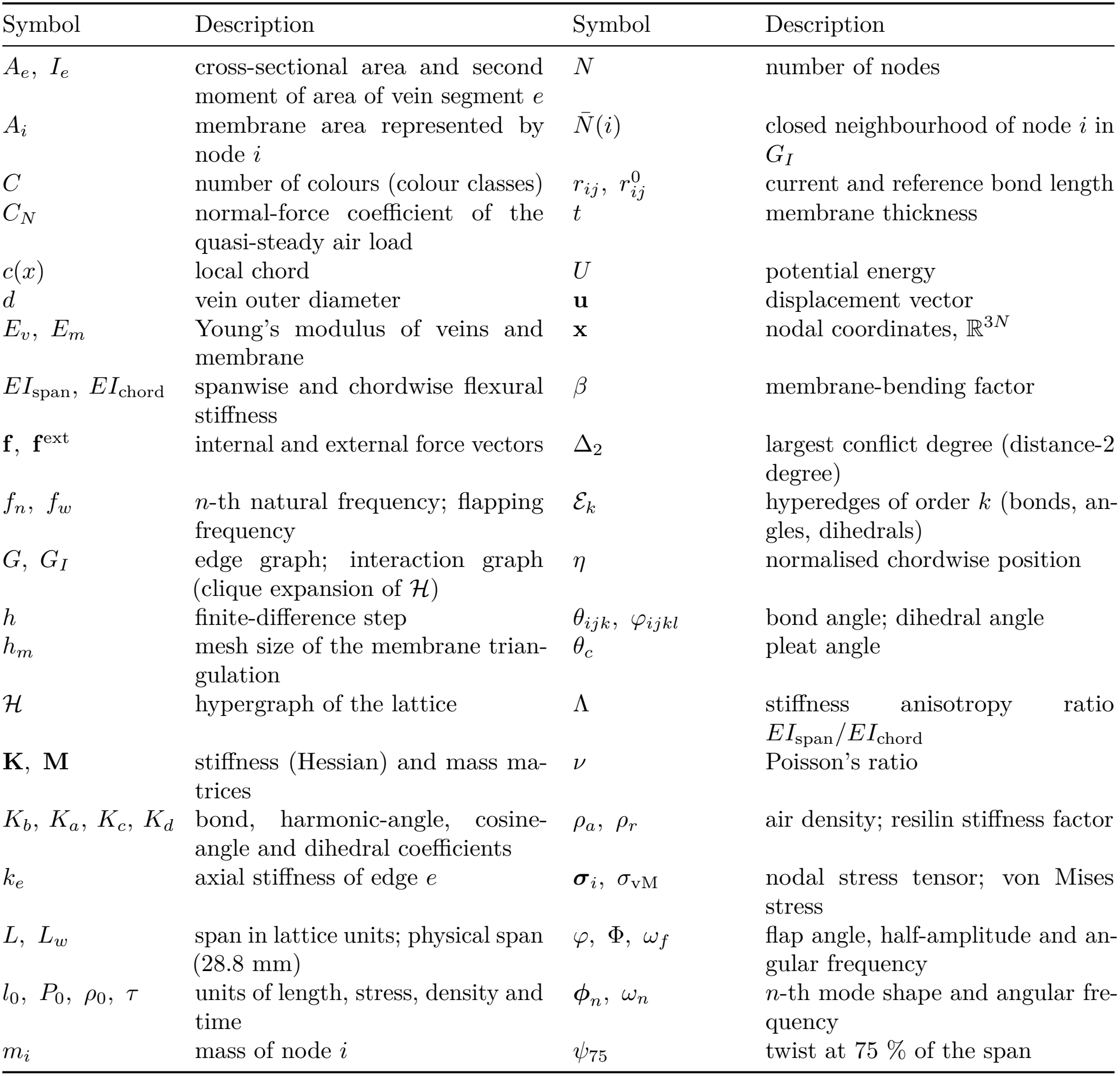
Nomenclature.

| Symbol | Description | Symbol | Description |
|---|---|---|---|
| *A*<sub>*e*</sub>, *I*<sub>*e*</sub> | cross-sectional area and second moment of area of vein segment *e* | *N* | number of nodes |
| *A*<sub>*i*</sub> | membrane area represented by node *i* | *N̄*(*i*) | closed neighbourhood of node *i* in *G*<sub>*I*</sub> |
| *C* | number of colours (colour classes) | *r*<sub>*ij*</sub>, *r*<sub>*ij*</sub><sup>0</sup> | current and reference bond length |
| *C*<sub>*N*</sub> | normal-force coefficient of the quasi-steady air load | *t* | membrane thickness |
| *c*(*x*) | local chord | *U* | potential energy |
| *d* | vein outer diameter | **u** | displacement vector |
| *E*<sub>*v*</sub>, *E*<sub>*m*</sub> | Young's modulus of veins and membrane | **x** | nodal coordinates, ℝ<sup>3*N*</sup> |
| *EI*<sub>span</sub>, *EI*<sub>chord</sub> | spanwise and chordwise flexural stiffness | *β* | membrane-bending factor |
| **f**, **f**<sup>ext</sup> | internal and external force vectors | Δ<sub>2</sub> | largest conflict degree (distance-2 degree) |
| *f*<sub>*n*</sub>, *f*<sub>*w*</sub> | *n*-th natural frequency; flapping frequency | ℰ<sub>*k*</sub> | hyperedges of order *k* (bonds, an-gles, dihedrals) |
| *G*, *G*<sub>*I*</sub> | edge graph; interaction graph (clique expansion of ℋ) | *η* | normalised chordwise position |
| *h* | finite-difference step | *θ*<sub>*ijk*</sub>, *φ*<sub>*ijkl*</sub> | bond angle; dihedral angle |
| *h*<sub>*m*</sub> | mesh size of the membrane trian-gulation | *θ*<sub>*c*</sub> | pleat angle |
| ℋ | hypergraph of the lattice | Λ | stiffness anisotropy ratio *EI*<sub>span</sub>/*EI*<sub>chord</sub> |
| **K**, **M** | stiffness (Hessian) and mass ma-trices | *ν* | Poisson's ratio |
| *K*<sub>*b*</sub>, *K*<sub>*a*</sub>, *K*<sub>*c*</sub>, *K*<sub>*d*</sub> | bond, harmonic-angle, cosine-angle and dihedral coefficients | *ρ*<sub>*a*</sub>, *ρ*<sub>*r*</sub> | air density; resilin stiffness factor |
| *k*<sub>*e*</sub> | axial stiffness of edge *e* | ***σ***<sub>*i*</sub>, *σ*<sub>vM</sub> | nodal stress tensor; von Mises stress |
| *L*, *L*<sub>*w*</sub> | span in lattice units; physical span (28.8 mm) | *φ*, Φ, *ω*<sub>*f*</sub> | flap angle, half-amplitude and an-gular frequency |
| *l*<sub>0</sub>, *P*<sub>0</sub>, *ρ*<sub>0</sub>, *τ* | units of length, stress, density and time | ***ϕ***<sub>*n*</sub>, *ω*<sub>*n*</sub> | *n*-th mode shape and angular fre-quency |
| *m*<sub>*i*</sub> | mass of node *i* | *ψ*<sub>75</sub> | twist at 75 % of the span |

Insect wings are natural architected structures of this kind. A wing is a thin cuticular membrane carried by a network of tubular veins, and it has no internal muscles: its shape during flight follows passively from the architecture of veins and membrane under inertial and aerodynamic loads [6, 7]. Dragonfly wings are a particularly rich example. Longitudinal veins run from the wing base to the tip and alternate as ridges and valleys, so that the wing is pleated rather than flat. The pleated wing can be regarded as a folded plate in which each pleat side acts as a deep girder, the cross veins act as stiffeners and the membrane carries shear in tension [8]. Measurements across many insect species found the spanwise flexural stiffness to be one to two orders of magnitude larger than the chordwise flexural stiffness [9], and the stiffness falls off from the wing base towards the tip and from the leading towards the trailing edge [7]. Local features add further functions: the nodus acts as a one-way hinge that makes the wing deform asymmetrically [10], flexible resilin-containing vein joints help the wing avoid failure [11, 12], and the vein network raises the fracture toughness of the wing [13]; the functional roles of these components have been reviewed by Rajabi and Gorb [14]. The cross veins between the longitudinal veins form a polygonal network that varies even between the left and right wings of one individual. Hoffmann et al. [15] showed, on 232 species of dragonflies and damselflies, that these cells closely resemble a Voronoi tessellation of evenly spaced seeds placed within the regions bounded by the primary veins, followed by anisotropic growth of the wing.

The structural response of a dragonfly wing has been computed with the finite element method. Jongerius and Lentink [16] reconstructed a forewing of *Sympetrum vulgatum* (span 28.8 mm) from a micro-computed-tomography scan and modelled the veins as hollow beams and the membrane as thin shells, with Young’s moduli of 6 GPa and 3.75 GPa. Their model gave a first bending mode at 154 Hz, about 4.8 times the 32.3 Hz flapping frequency of hovering flight, and inertial loads 1.5 to 3 times larger than the aerodynamic loads; under the combined loads the tip deflected by about 1.5 mm and the wing twisted by about 7°. These results make the wing an attractive benchmark: it is a three-dimensional, strongly heterogeneous lattice whose deformation is dominated by its architecture and whose loads are well characterised.

Particle-based simulation codes such as LAMMPS [17] offer a convenient route to model such lattices. The same input that defines the topology, as lists of bonds, angles and dihedrals, also defines the interaction potentials, and recent bonded-particle methods extend the approach to breakable mechanical networks [18]. For a stiff, slender structure such as a wing, however, the natural tools of these codes are poorly suited. The veins are about six orders of magnitude stiffer in stretching than the membrane is in bending, so explicit time integration needs a time step that is a tiny fraction of the flapping period, and energy minimisation converges very slowly on the resulting ill-conditioned energy landscape. A linear structural analysis, by contrast, needs only the stiffness matrix **K**, the Hessian of the potential energy, after which static deflections, vibration modes and stresses follow from sparse linear algebra. Particle codes compute forces but not Hessians, and deriving analytic Hessians for every bonded interaction style is laborious and error-prone.

A Hessian can be obtained from forces alone by finite differences, but a naive scheme perturbs one degree of freedom at a time and needs 6*N* force evaluations for *N* nodes in three dimensions with central differences. Curtis, Powell and Reid [19] observed that columns of a sparse Jacobian that share no non-zero row can be estimated together from a single perturbation. Coleman and Moré [20] showed that finding the fewest such groups is a graph-colouring problem and is NP-hard in general, and analysed greedy orderings for it. For symmetric Hessians, the direct estimation of every entry from grouped perturbations corresponds to a distance-2 colouring of the adjacency graph [21, 22], and exploiting symmetry further leads to star and acyclic colourings [23]; Gebremedhin, Manne and Pothen [24] review these connections. Standard greedy heuristics, including largest-first, smallest-last [25] and saturation-degree (DSATUR) [26] orderings, give small colour counts on sparse graphs. These methods are well established in numerical optimisation, but they are rarely connected to the interaction structure of architected lattices, in which the sparsity of **K** is set by interactions that involve two, three and four nodes at once.

In this work we treat the bonded lattice explicitly as a hypergraph [27], with hyperedges of order two, three and four for axial stretching, vein bending and membrane bending. The clique expansion of the hypergraph gives the force-dependency graph whose closed neighbourhoods fix the sparsity of **K**, and a distance-2 colouring of that graph determines which nodes can be perturbed together. LAMMPS is used as an unmodified force engine. The contributions of the paper are:

1. a parametric generator of a three-dimensional dragonfly-forewing lattice built from published morphology, with longitudinal veins, Voronoi cross veins, a corrugated cross-section, tapered hollow veins, a variable membrane thickness and a pterostigma;
2. a hypergraph formulation that links the interaction orders of the lattice to the block-sparsity pattern of its stiffness matrix;
3. a graph-colouring-based finite-difference reconstruction of **K** from LAMMPS forces that needs 6*C* instead of 6*N* force evaluations, where *C* is the number of colours;
4. a pipeline that uses the reconstructed matrix for static, modal and quasi-static flapping analyses and recovers per-node stresses in LAMMPS, together with a protocol for verifying the reconstruction.

Section 2 describes the methodology, Section 3 presents the results for the baseline wing and two variants, Section 4 discusses what they show about the method and about the wing, and Section 5 concludes.

## 2 Methodology

### 2.1 Overview of the computational framework

Fig. 1 summarises the framework. The wing architecture is generated from morphological and material data (Section 2.2) and written as a LAMMPS data file whose bonds, angles and dihedrals form the hyperedges of a hypergraph (Section 2.3). The potential energy of each interaction order (Section 2.4) fixes the locality of the forces and hence the sparsity of the stiffness matrix (Section 2.5). A distance-2 colouring of the interaction graph groups the nodes that can be perturbed simultaneously, and coloured central differences of LAMMPS forces give the sparse stiffness matrix (Section 2.6). This matrix is used for static analysis, modal analysis and a quasi-static analysis of flapping (Sections 2.7 to 2.9), after which stresses are recovered in LAMMPS as the linear response to the computed displacement (Section 2.10). Section 2.11 gives the verification protocol and Section 2.12 the implementation.

**Figure 1.**
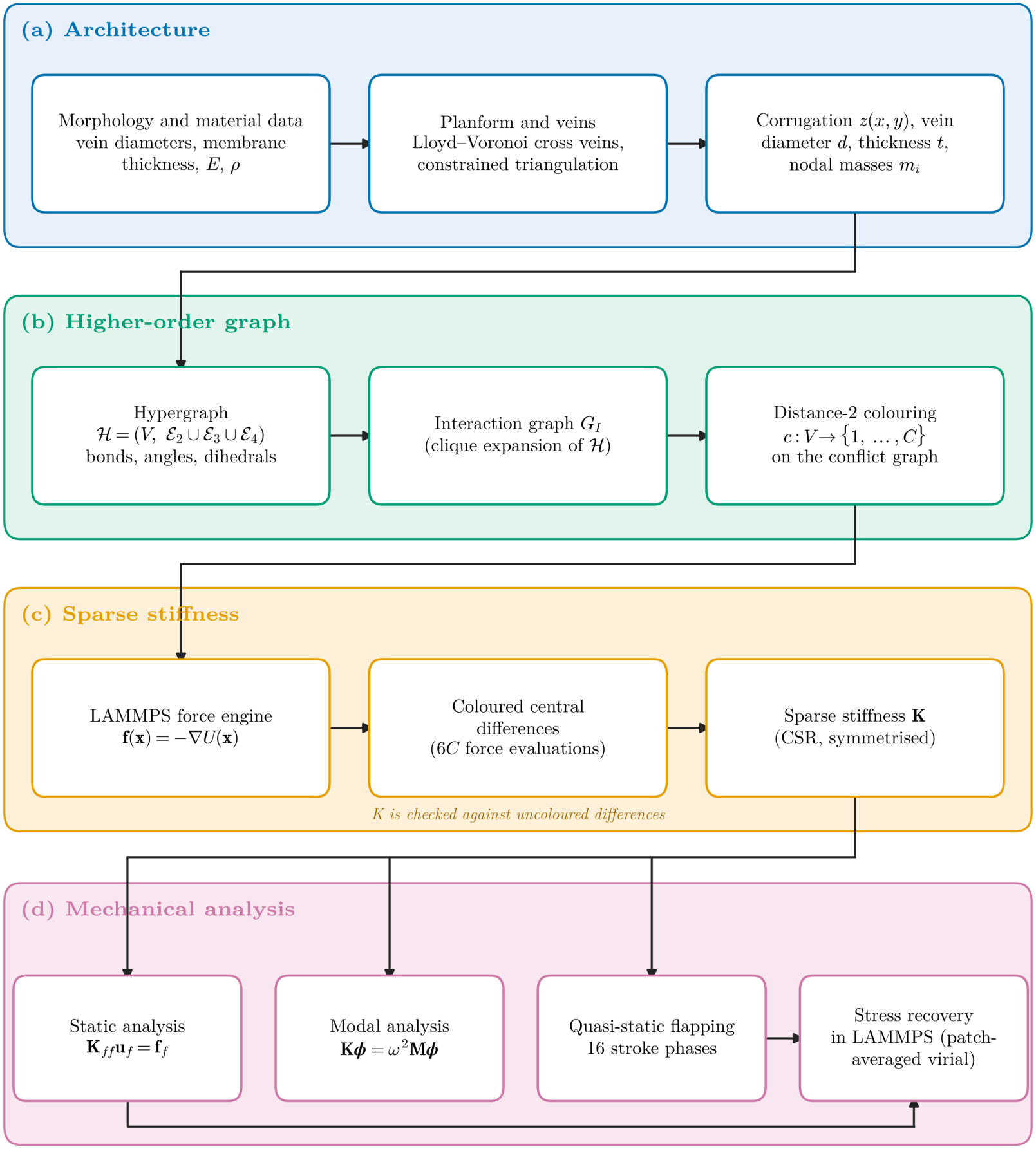
Computational framework. (a) The architecture is generated from morphological and material data. (b) The bonded lattice is represented as a hypergraph, expanded into an interaction graph and coloured. (c) Coloured central differences of LAMMPS forces give the sparse stiffness matrix, which is checked against uncoloured differences. (d) The matrix is used for static, modal and quasi-static flapping analyses, followed by stress recovery.

### 2.2 Wing architecture and discretisation

#### 2.2.1 Units

The model is dimensionless. Lengths are expressed in units of *l*_0_, stresses in units of *P*_0_ and densities in units of *ρ*_0_, with

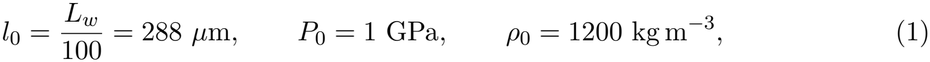

where *L*_*w*_ = 28.8 mm is the span of the *Sympetrum vulgatum* forewing [16]. The derived units of time, force and mass are

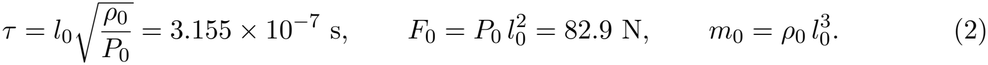

With this choice Young’s moduli enter in GPa, the material density is unity, and the mass of a node equals its volume in units of 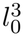.

#### 2.2.2 Planform and vein network

The wing occupies 0 *≤x≤ L* in the spanwise direction, with *L* = 100 *l*_0_, and *−c*(*x*) *≤y ≤*0 in the chordwise direction, the leading edge lying along *y* = 0. The chord is

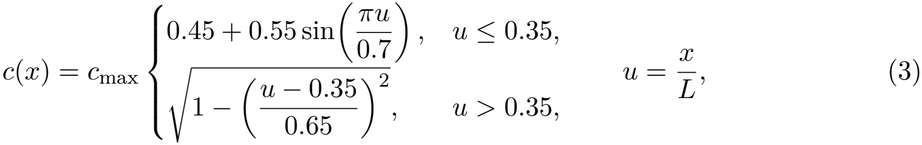

with *c*_max_ = *L/*4 (7.2 mm). Eight longitudinal veins are laid down first. Four run parallel to the leading edge at offsets of 0, 0.26, 0.52 and 0.84 mm. Four posterior veins start at the root at 32 %, 47 %, 63 % and 80 % of the local chord and meet the trailing edge at 97 %, 85 %, 68 % and 45 % of the span. A root vein, a margin vein along the trailing edge, the nodus at *u* = 0.45 and a pterostigma cell between the first two leading-edge veins over 0.83 *≤ u ≤* 0.89 complete the primary architecture (Fig. 2a).

**Figure 2.**
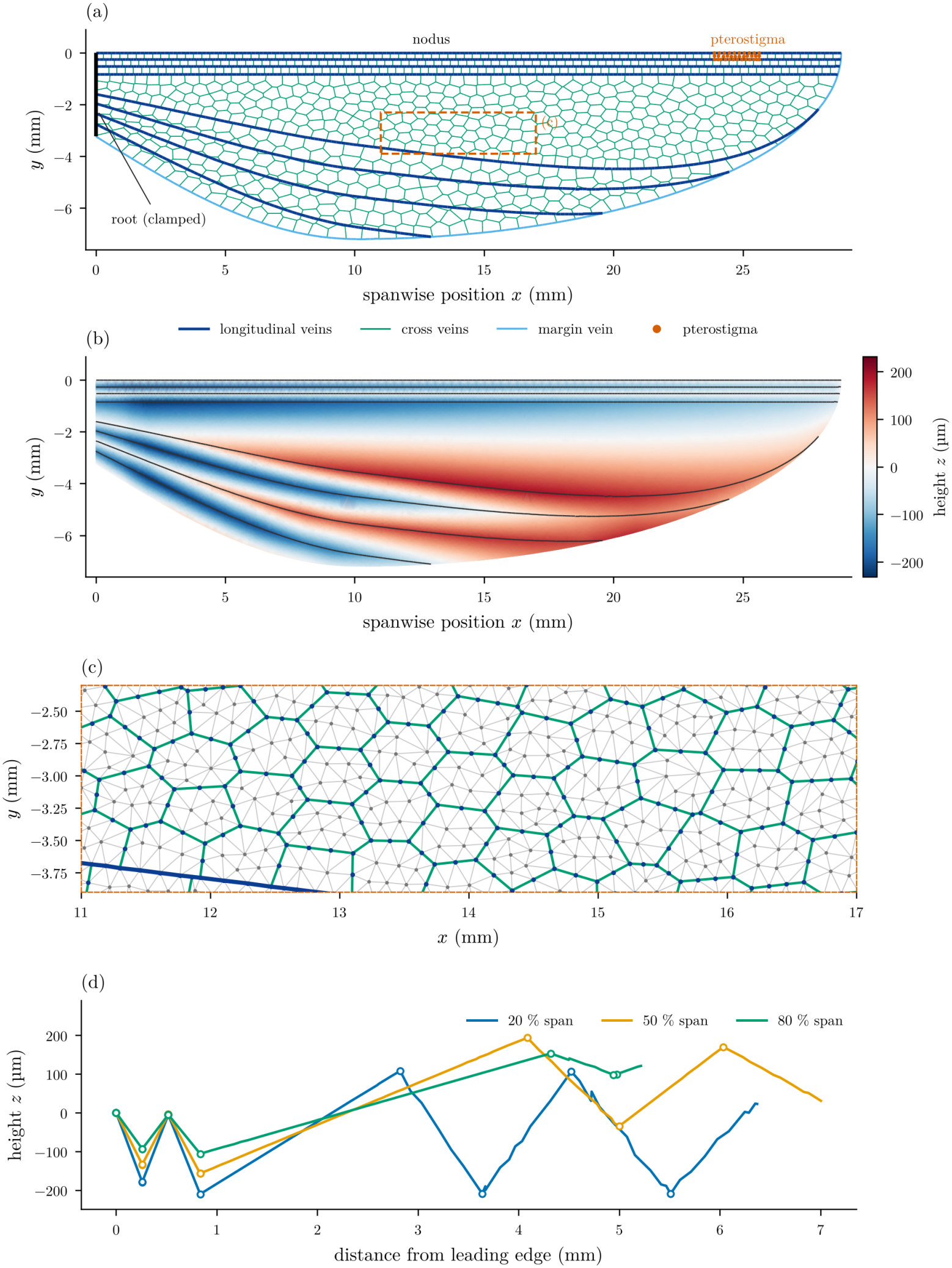
Dragonfly-forewing lattice (baseline, corrugated). (a) Planform with longitudinal veins, Voronoi and ladder cross veins, margin vein and clamped root; orange dots mark the pterostigma nodes and the dashed box the window shown in (c). (b) Height *z* of the corrugated surface; ridges are red and valleys blue, and black lines are the longitudinal veins. (c) Detail: cross veins (green), a longitudinal vein (dark blue) and the constrained triangulation of the membrane (grey). (d) Cross-sections at 20 %, 50 % and 80 % of the span; open circles are nodes of longitudinal veins.

The cross veins are generated in two ways. Between the closely spaced leading-edge veins they form staggered ladder cells with a spacing of 1.1 *l*_0_. In the posterior regions bounded by the longitudinal veins they follow the Voronoi model of Hoffmann et al. [15]. In each region, *n* = round(*A*_*r*_*/A*_cell_) seeds are distributed by 40 iterations of Lloyd’s algorithm [28], the region is first compressed in *x* by a growth factor *g* = 1.4, the Voronoi ridges are clipped to it, and the result is stretched back to represent anisotropic growth. The target cell area grows towards the trailing edge and the tip,

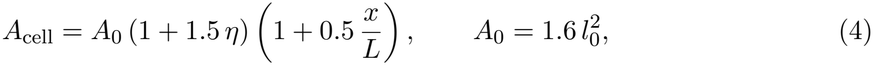

where *η* is the normalised chordwise position of the region centroid behind the leading-edge veins. The union of all vein segments is converted into a planar straight-line graph: vertices closer than 0.12 *l*_0_ are merged and crossings are re-noded until the graph is clean. The graph is then triangulated with a constrained, quality Delaunay triangulation (Triangle [29]) with a minimum angle of 20°, a maximum triangle area of 0.43 *h*_*m*_^2^ with the mesh size *h*_*m*_ = 0.7 *l*_0_, and no Steiner points on vein segments, so that every vein segment is a triangle edge. Triangles outside the outline are discarded. The resulting baseline wing has *N* = 7694 nodes and 22,699 edges, of which 5,270 are vein segments (Fig. 2c).

#### 2.2.3 Corrugation

The longitudinal veins alternate as ridges (*s*_*k*_ = +1) and valleys (*s*_*k*_ = *−* 1). At a spanwise station *x* the veins present are ordered from the leading edge, *y*_0_ *> y*_1_ *>* …, and the height changes from one vein to the next by

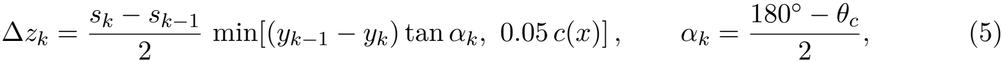

with a pleat angle that opens from the root and leading edge towards the tip and trailing edge,

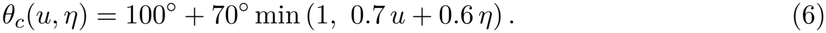

The cap of 5 % of the local chord keeps the pleats within the physical range, because the model has fewer longitudinal veins than the real wing and its pleats are wider. The height of every node is interpolated linearly in *y* between the veins at its spanwise station. The maximum corrugation depth is 425 µm (Fig. 2b,d). Setting *z ≡* 0 gives the flat comparison wing.

#### 2.2.4 Material fields and nodal masses

Veins are hollow cuticle tubes with a wall thickness of three quarters of the radius [16], so that for an outer radius *R* = *d/*2

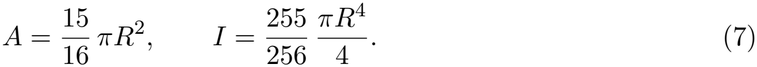

The longitudinal veins taper linearly along the span, *d*_*k*_(*x*) = *d*_*k*,0_ (1 *−* 0.5 *u*), with root diameters *d*_*k*,0_ of 150, 110, 100, 100, 90, 80, 75 and 75 µm; cross veins have *d* = 30 µm, the margin vein 40 µm and the root vein 150 µm. The membrane thickness is

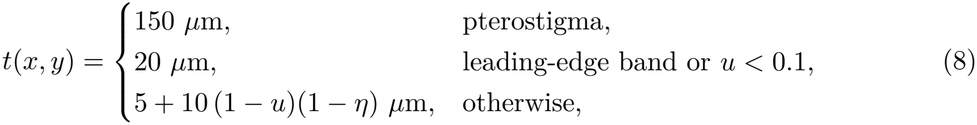

within the ranges reported for this wing [16]. Veins and membrane have Young’s moduli *E*_*v*_ = 6 GPa and *E*_*m*_ = 3.75 GPa, Poisson’s ratio *ν* = 0.49 and density 1200 kg/m^3^ [16]. The mass of node *i* is the volume it represents,

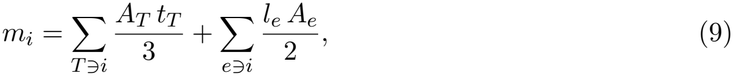

where the first sum runs over the membrane triangles *T* that contain the node and the second over its vein segments *e*. The total mass of the baseline wing is 3.87 mg. Two variants are generated from the same vein network: a flat wing, and a wing with resilin joints, in which the axial and bending stiffness of cross-vein ends that meet valley veins are multiplied by *ρ*_*r*_ = 0.02.

### 2.3 Higher-order graph representation

#### 2.3.1 Graph and hypergraph

The node set *V* = *{*1, …, *N}* carries the positions **x**_*i*_ *∈* ℝ^3^, assembled into 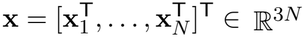 ℝ^3*N*^. The pairwise connectivity defines a graph *G* = *(V,E)* with adjacency matrix

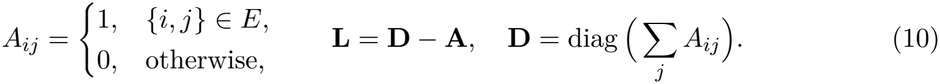

The graph Laplacian **L** describes connectivity but not stiffness: two lattices with the same graph can respond very differently, because the stiffness of a member depends on its orientation in space as well as on its connectivity (Section 2.5). Moreover, the bending of a vein depends on three nodes and the bending of the membrane on four, and neither can be written as a sum of pairwise terms. The lattice is therefore represented as a hypergraph [27]

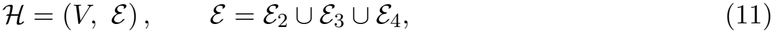

whose hyperedges of order two, three and four are the bonds, angles and dihedrals of the LAMMPS data file (Fig. 3a–c). For the baseline wing, |ℰ_2_|= 22,699, |ℰ_3_| = 8,080 and |ℰ_4_| = 20,972. Membership of nodes in hyperedges is recorded by the incidence matrix **H** *∈* {0, 1}^*N ×*|ℰ|^, *H*_*ie*_ = 1 if *i ∈ e*, while the order of the nodes within each hyperedge is kept separately, because it is needed to evaluate angles and dihedrals.

**Figure 3.**
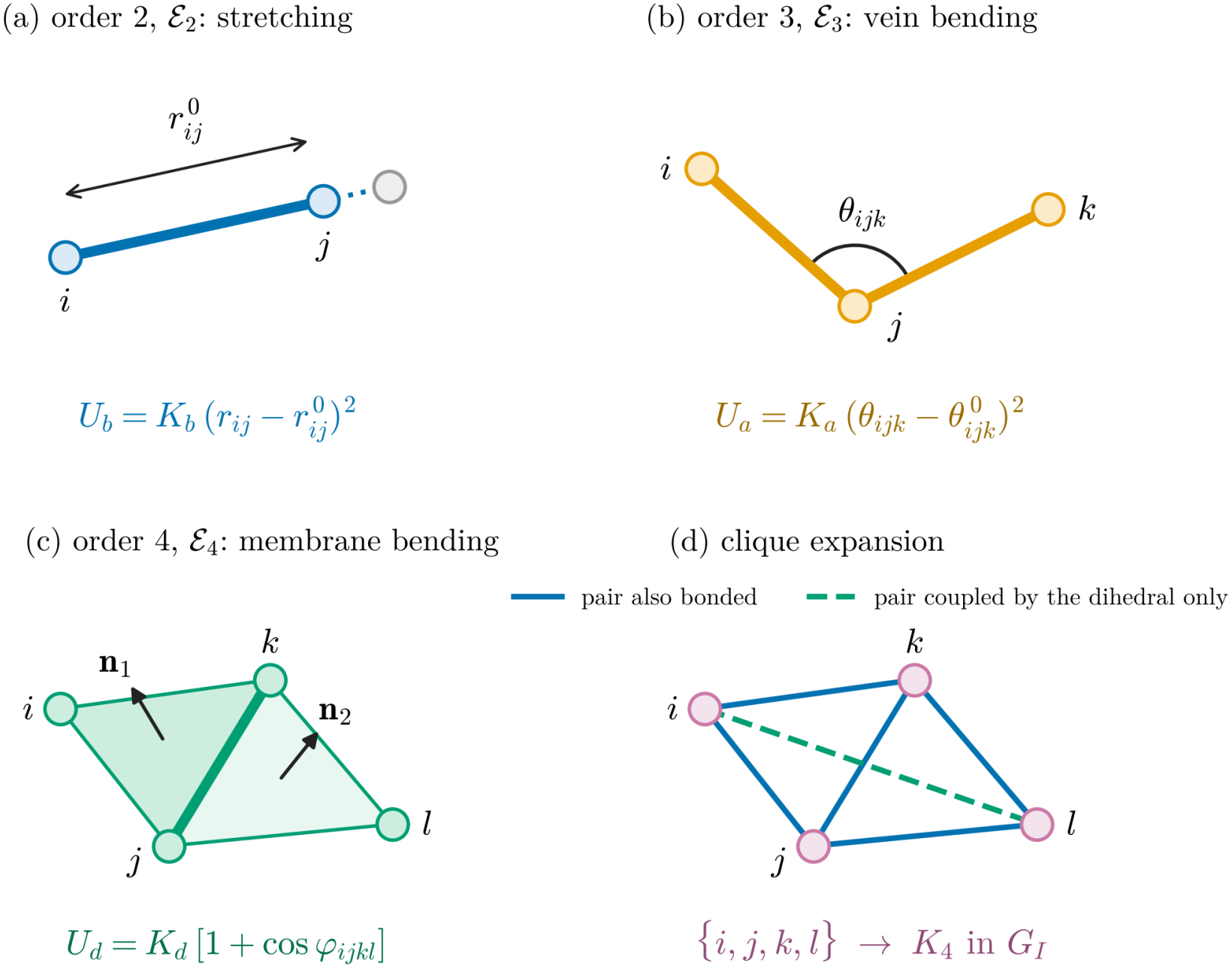
Interaction orders of the lattice and their clique expansion. (a) Bonds (ℰ_2_) resist stretching of vein segments and membrane edges. (b) Angles (ℰ_3_) resist bending of veins and rotation at vein joints. (c) Dihedrals (ℰ_4_) resist bending of the membrane across an edge shared by two triangles. (d) Every hyperedge becomes a clique in the interaction graph *G*_*I*_; the dashed green edge joins two nodes that interact only through the dihedral.

#### 2.3.2 Interaction graph

The force on a node depends only on the positions of the nodes that share a hyperedge with it. This dependency is captured by the clique expansion of *H*, the interaction graph

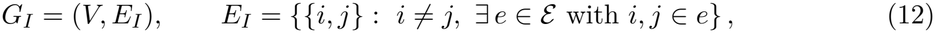

in which every hyperedge of order *k* becomes a complete subgraph *K*_*k*_ (Fig. 3d). The closed neighbourhood of node *i* in *G*_*I*_ is

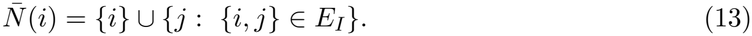

In the baseline wing 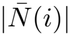 ranges from 5 to 22, with a mean of 13.1.

### 2.4 Potential energy of the lattice

The total potential energy is the sum over the three interaction orders,

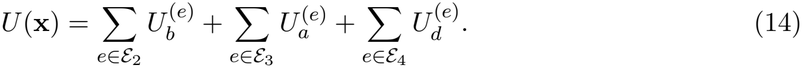

No non-bonded pair interactions are included, so the energy, and hence the force on each node, depends only on the hyperedges.

#### 2.4.1 Stretching (order two)

For a bond *e* = *{i, j}* of reference length 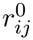,

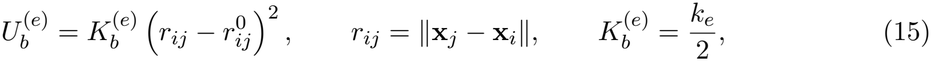

where *k*_*e*_ is the axial stiffness of the edge and the factor 1/2 follows the LAMMPS convention for harmonic bonds. The reference length is the as-built length, so the reference configuration is free of bond forces. A vein segment of length *l*_*e*_ contributes *E*_*v*_*A*_*e*_*/l*_*e*_, and each membrane triangle *T* adjacent to the edge contributes the stiffness of an equilateral spring network that is equivalent to an isotropic sheet of thickness *t*_*T*_ [4]:

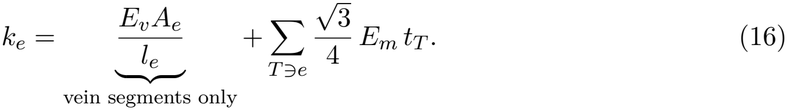

The spring network represents a sheet with Poisson’s ratio 1/3 rather than the value of 0.49 used for bending, a common limitation of central-force lattices.

#### 2.4.2 Vein bending (order three)

For two vein segments of lengths *l*_1_ and *l*_2_ that meet at node *j* with the included angle *θ*_*ijk*_, Euler–Bernoulli beam theory gives a bending energy 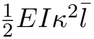 for a curvature 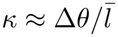 spread over the mean length 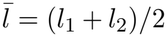. This defines the rotational stiffness and the angle potential

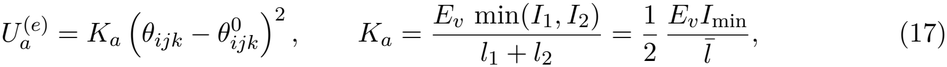

with 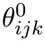 the as-built angle. The smaller second moment of area governs a joint between veins of different diameters. For a straight vein, *θ*^0^ *→* 180^*°*^, the harmonic form becomes numerically singular in LAMMPS, so angles with *θ*^0^ *≥* 179.9^*°*^ use

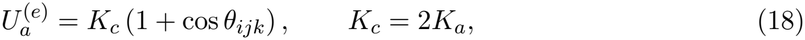

which has the same curvature at the straight configuration, since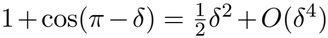. Angles with *θ*^0^ *<* 20^*°*^ are omitted. At the nodus, *K* _*a*_ of the first two leading-edge veins is multiplied by 0.2 to represent its flexible joint [10], and in the resilin variant *K*_*a*_ of cross-vein joints at valley veins is multiplied by *ρ*_*r*_.

#### 2.4.3 Membrane bending (order four)

The membrane resists bending across every edge shared by two triangles, vein edges included, through the dihedral angle *φ*_*ijkl*_ between the triangles (*i, j, k*) and (*j, k, l*) (Fig. 3c). With **b**_1_ = **x**_*i*_ *−* **x**_*j*_, **b**_2_ = **x**_*j*_ *−* **x**_*k*_ and **b**_3_ = **x**_*l*_ *−* **x**_*k*_,

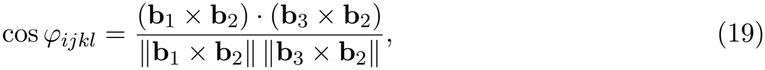

so that a flat pair of triangles has *φ* = 180^*°*^. The energy is

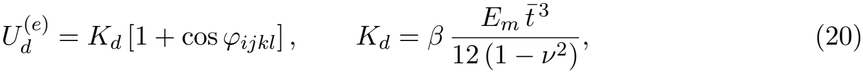

where 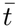 is the mean thickness of the two triangles and the bracketed factor is the flexural rigidity of a thin plate. For small deviations 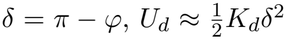. The factor *β* = 10 is a model choice that stiffens membrane bending on the coarse mesh. Because the energy is minimal for a flat pair, dihedrals are applied only to edges that are flat in the as-built wing (*φ*^0^ *≥*178^*°*^). The 1,291 creased edges along the pleat lines are left without a dihedral: they are held by the three-dimensional truss of the pleats, and leaving them out keeps the reference configuration free of membrane prestress. Edges whose triangles have an angle below 8° are also excluded.

### 2.5 Forces, stiffness and locality

The internal force vector is the negative gradient of the energy, and the stiffness matrix is the Hessian:

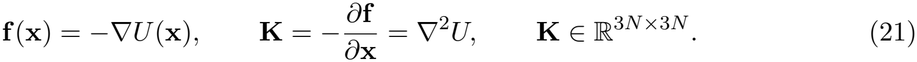

Writing **K** in 3 *×* 3 blocks 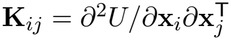, each hyperedge contributes only to the blocks of the nodes it contains,

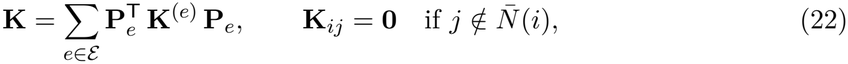

where **P**_*e*_ extracts the coordinates of the nodes of *e* and **K**^(*e*)^ is the local Hessian of *U* ^(*e*)^. The structural sparsity of **K** is therefore that of *G*_*I*_ with self-loops, expanded into 3*×*3 blocks, and the number of structurally non-zero entries is

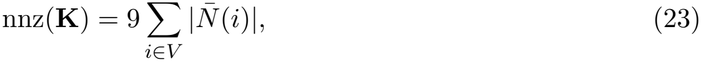

which is 905,130 for the baseline wing, or 0.17 % of the 3*N ×* 3*N* entries (Fig. 5a). The geometry enters the values of the blocks. For a stress-free bond with unit vector **n** = (**x**_*j*_ *−* **x**_*i*_)*/r*_*ij*_,

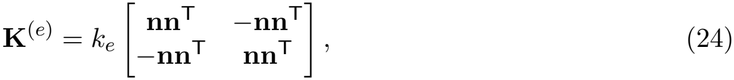

so two lattices with identical graphs but different embeddings, such as the corrugated and flat wings, have the same sparsity pattern but different stiffness matrices. In a flat sheet, **nn**^⊤^ has no out-of-plane component and out-of-plane stiffness comes only from the angle and dihedral terms. In the corrugated wing, the inclined pleat faces couple in-plane stretching to out-of-plane bending.

**Figure 4.**
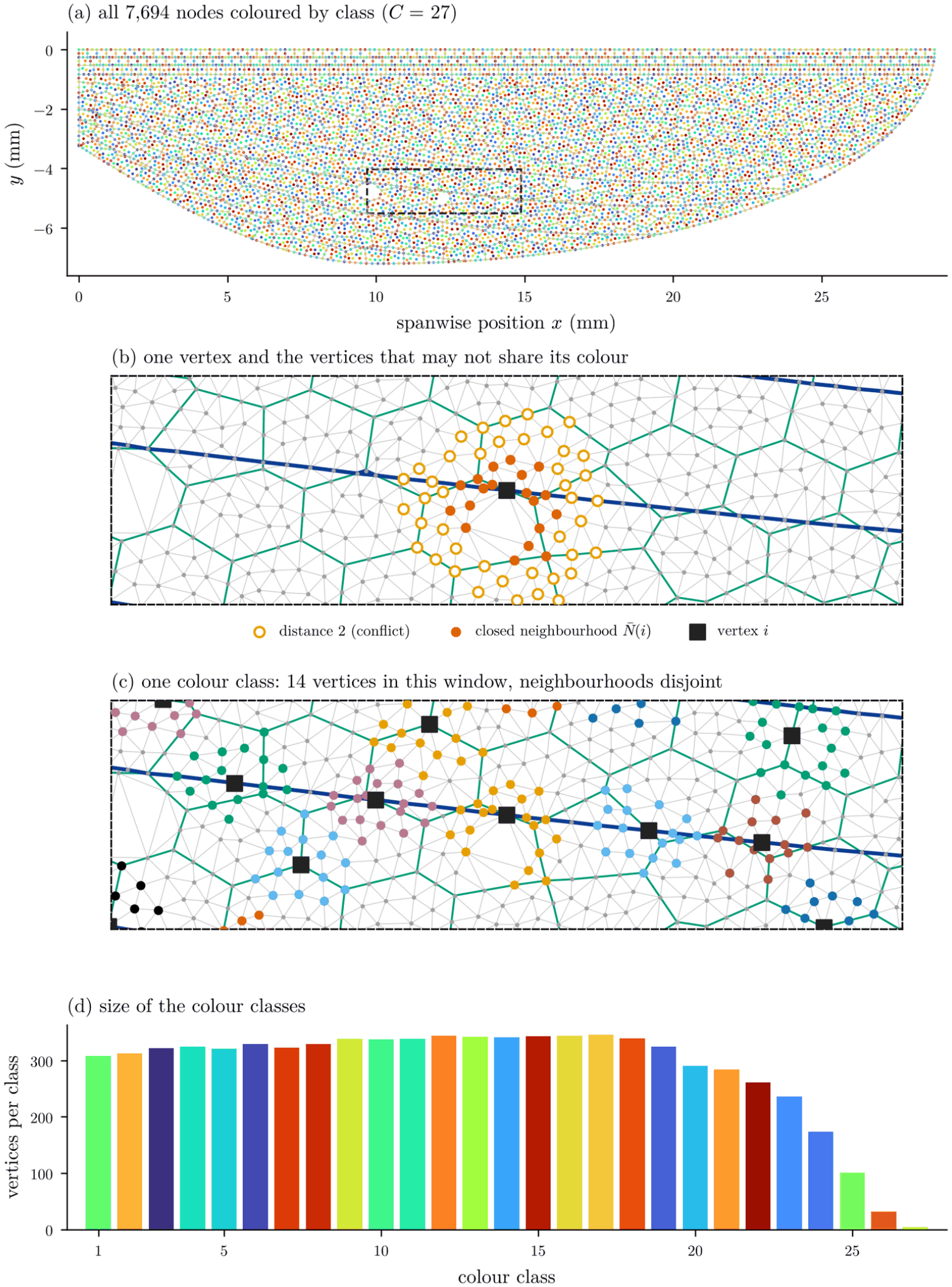
Distance-2 colouring of the interaction graph of the baseline wing. (a) All *N* = 7694 nodes coloured by their colour class (*C* = 27); the dashed box is the window of (b) and (c). (b) A vein node *i* (square), its closed neighbourhood 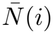 (filled red) and the nodes at distance two (open orange), none of which may share its colour. (c) The nodes of one colour class in the same window; their closed neighbourhoods, each in its own colour, do not overlap, so all of them can be perturbed at once. (d) Number of nodes in each colour class, coloured as in (a).

**Figure 5.**
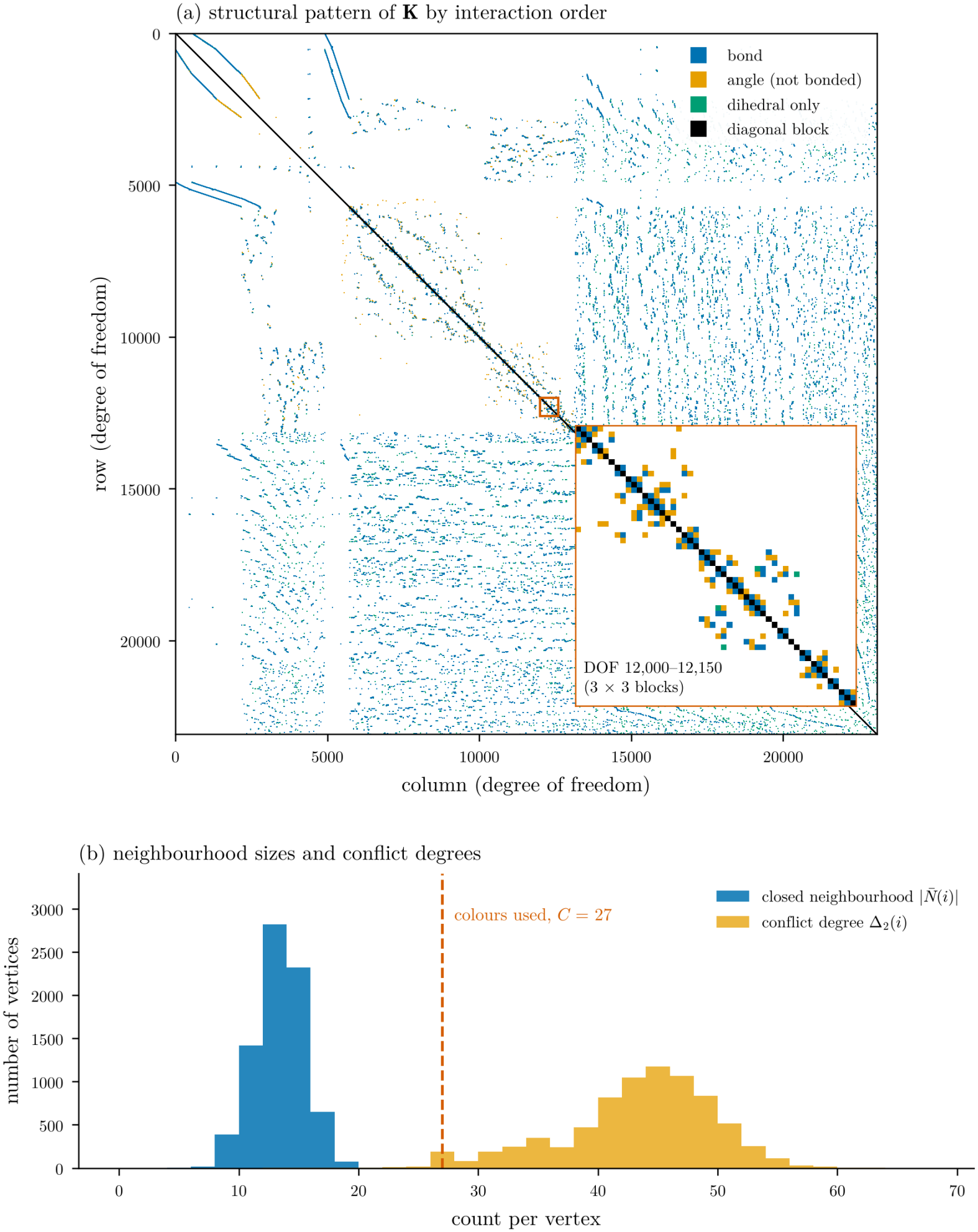
Sparsity of the stiffness matrix of the baseline wing. (a) Structural pattern of the 3*N×* 3*N* matrix in the node order of the data file (905,130 non-zeros, 0.17 %), each 3 *×* 3 block coloured by the lowest-order interaction that couples the two nodes; the inset enlarges the boxed region. (b) Distribution of the closed-neighbourhood size 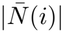 and of the conflict degree Δ_2_(*i*); the dashed line marks the number of colours used.

### 2.6 Graph-colouring-based reconstruction of the stiffness matrix

#### 2.6.1 Central differences

Let **e**_*iα*_ be the unit vector of coordinate *α ∈ {x, y, z}* of node *i*. Expanding the forces about **x**,

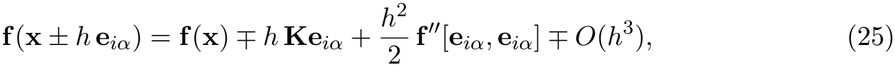

and subtracting the two expansions gives the central-difference estimate of column *iα*,

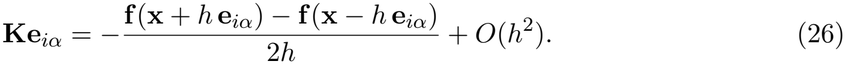

Estimating every column in this way needs 2 *×* 3*N* = 6*N* force evaluations, 46,164 for the baseline wing, although each column has at most 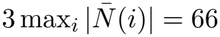 non-zero entries.

#### 2.6.2 Simultaneous perturbation and the colouring condition

Let *S ⊂ V* be a set of nodes that are perturbed together along direction *α*, 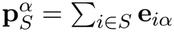. The force change at node *j* is

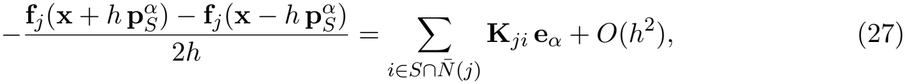

because 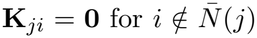. Every block **K**_*ji*_**e**_*α*_ can be read off without mixing if each node *j* has at most one perturbed node in its closed neighbourhood:

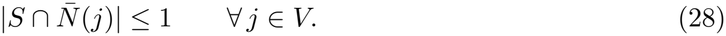

Two nodes *i* and *k* violate the condition exactly when they share a neighbour or are neighbours, that is, when their distance in *G*_*I*_ is one or two. The admissible groups are therefore the colour classes of a distance-2 colouring of *G*_*I*_, equivalently a proper colouring of the conflict graph 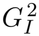:

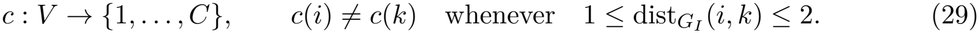

For a colour class *S*_*c*_ = *c*^*−*1^(*c*) and for every node *j* with 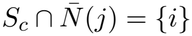, the recovery is

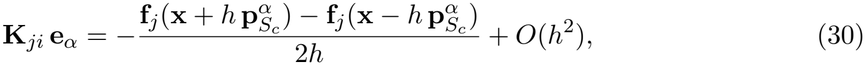

which is exact up to the truncation error of the single-column formula, (26): the grouping introduces no approximation beyond that of the difference formula. Each colour and direction needs two force evaluations, so the whole matrix needs

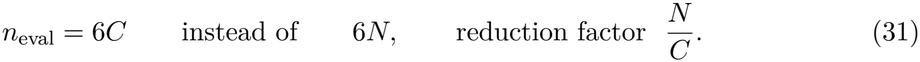

The estimated matrix is symmetrised, 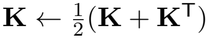, and stored in compressed sparse row format. The perturbation is *h* = 10^*−*5^ *l*_0_ (2.9 nm).

##### Algorithm 1. Greedy distance-2 colouring and coloured reconstruction of the stiffness matrix.

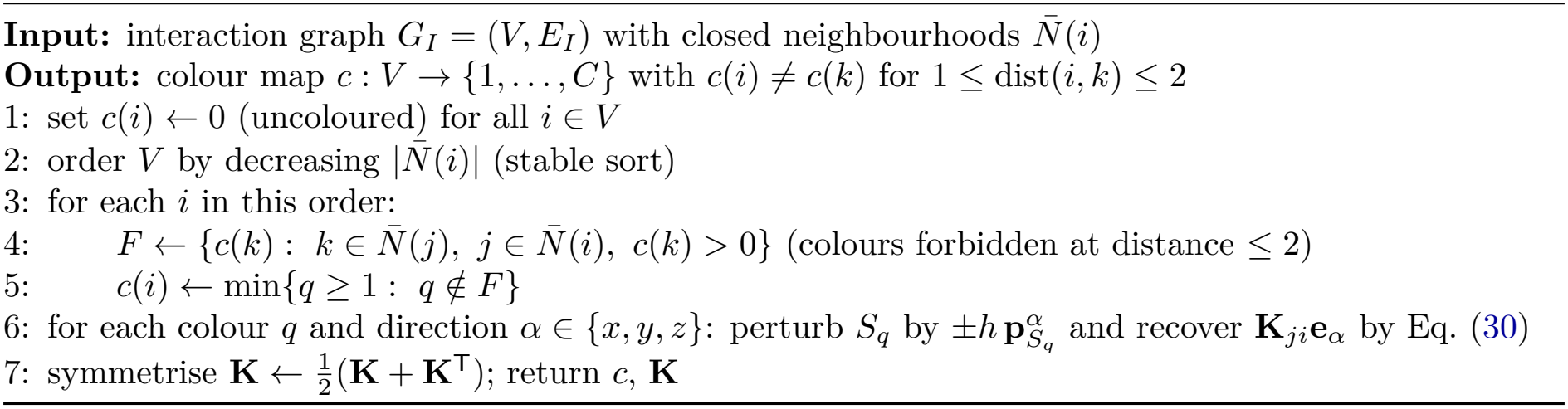

#### 2.6.3 Greedy colouring

Finding the minimum *C* is NP-hard in general [20, 21], so a greedy heuristic is used (Algorithm 1). Nodes are visited in order of decreasing closed-neighbourhood size 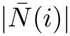, and each receives the smallest colour not used within distance two:

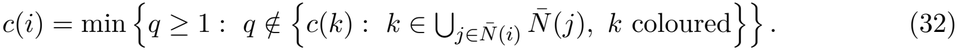

The colour count is bounded from below by the largest clique of 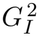, which contains every closed neighbourhood, and from above by the greedy bound:

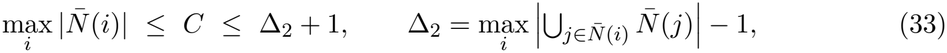

where Δ_2_ is the largest conflict degree. For the baseline wing these bounds are 22≤ *C* ≤64. The greedy colouring gives *C* = 27 classes of 4 to 346 nodes (Fig. 4), which reduces the number of force evaluations from 46,164 to 162, a factor of 285. Because the conflict degree depends only on the local connectivity, *C* remains bounded as the lattice is refined, while *N* grows. Other orderings, namely largest-first by conflict degree, smallest-last [25] and DSATUR [26], and colourings that exploit symmetry [23, 24], can only change *C* and are compared in the same framework.

### 2.7 Static analysis

For a small displacement **u** about the reference configuration, the external load **f** ^ext^ satisfies

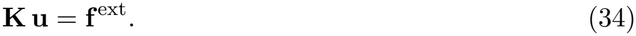

The as-built configuration carries a small, self-equilibrated residual force from the angle and dihedral terms of (18) and (20), whose minima at 180° differ slightly from the as-built angles (Euclidean norm 1.6 *×* 10^*−*2^ *F*_0_ for the baseline wing). It is reported and excluded from the load. The 44 nodes of the wing root are clamped. Partitioning the degrees of freedom into free (f) and clamped (c) sets,

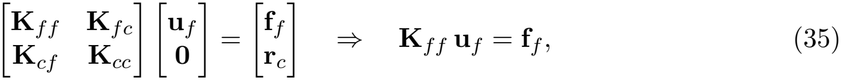

where **r**_*c*_ are the root reactions. **K**_*ff*_ is factorised once by sparse LU decomposition, **PK**_*ff*_ **Q** = **LU**, and the factors are reused for all load cases.

The directional bending stiffness is characterised by two cantilever tests. A force *F* normal to the wing at a node near the tip (*x*_tip_ = 0.989 *L*) gives the spanwise flexural stiffness, and a force at the trailing edge at 60 % of the span, with the leading-edge vein clamped, gives the chordwise flexural stiffness:

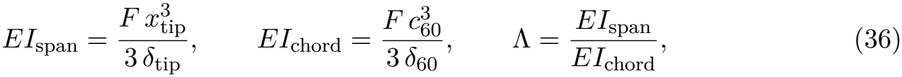

where *δ* are the computed deflections and *c*_60_ = *c*(0.6*L*). The anisotropy ratio Λ is compared with the range of 10 to 100 measured across insect wings [9].

### 2.8 Modal analysis

The mass matrix is diagonal, **M** = diag(*m*_1_, …, *m*_*N*_) ⊗ **I**_3_, with the nodal masses of (9), which include the heavy pterostigma. Harmonic free vibration, **u**(*t*) = ***ϕ*** *e*^i*ωt*^, of the clamped wing leads to the generalised eigenvalue problem

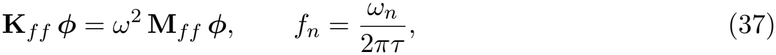

where *f*_*n*_ is the natural frequency in hertz. The six lowest modes are computed with the shift-invert Lanczos method at zero shift. Each frequency is the Rayleigh quotient of its mode,

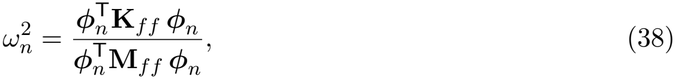

the ratio of elastic to kinetic energy, and a negative eigenvalue would signal an unstable configuration. A mode is classed as torsion when the difference between the vertical displacements of the leading and trailing edges at 75 % of the span exceeds half of the larger of the two, and as bending otherwise. The first bending frequency is compared with the 154 Hz of the finite element model of Jongerius and Lentink [16].

### 2.9 Quasi-static flapping analysis

The wing flaps about an axis through the root along the chord direction with

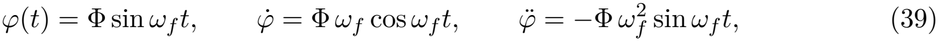

with *ω*_*f*_ = 2*πf*_*w*_, the hovering frequency *f*_*w*_ = 32.3 Hz and the half-amplitude Φ= 30^*°*^, so that the stroke amplitude is the 60° reported for hovering [16]. Because *f*_*w*_ is well below the first natural frequency, the deformation at each instant is computed as a static equilibrium in the frame that rotates with the wing, for 16 equally spaced phases *ω*_*f*_ *t*_*k*_ = 2*πk/*16 (Fig. 6a). In that frame, with reference coordinates (*X*_*i*_, *Z*_*i*_) along the span and normal to the wing, each node carries the centrifugal and Euler (angular-acceleration) forces of the rigid flapping motion,

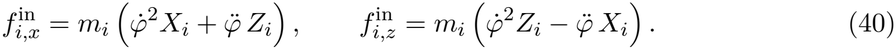

**Figure 6.**
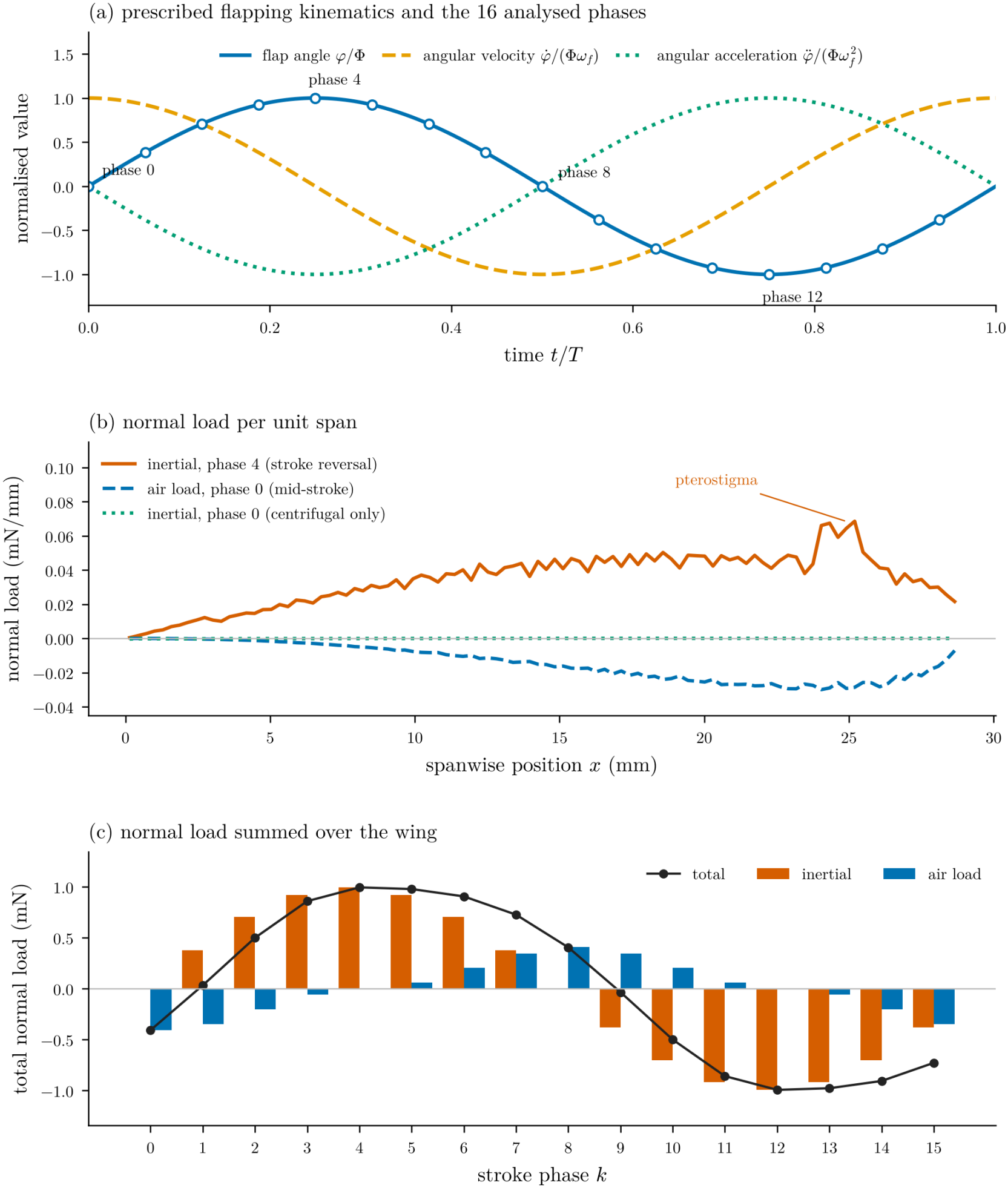
Flapping kinematics and loads on the baseline wing. (a) Normalised flap angle, angular velocity and angular acceleration over one period; circles mark the 16 analysed phases. (b) Normal load per unit span: inertial load at the stroke reversal (phase 4), air load at mid-stroke (phase 0) and inertial load at mid-stroke, where only the centrifugal term acts; the peak near 25 mm is the pterostigma. (c) Inertial load, air load and their sum integrated over the wing at each phase.

The Coriolis force vanishes in the quasi-static limit, in which the nodes do not move relative to the rotating frame. A quasi-steady normal air load, proportional to the square of the local flapping velocity 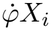 and to the membrane area *A*_*i*_ of the node, is added:

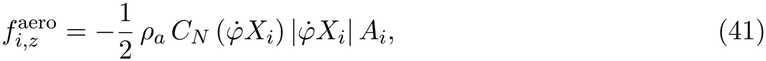

with the air density *ρ*_*a*_ = 1.2 kg/m^3^ and a normal-force coefficient *C*_*N*_ = 1.5, which is a model choice. The load at phase *k* is **f**_*k*_ = **f** ^in^ + **f** ^aero^ and the displacement follows from (35) with the stored factors. Integrated over the wing, the largest inertial normal load (at the stroke reversal) is 2.4 times the largest air load (at mid-stroke), within the ratio of 1.5 to 3 found by Jongerius and Lentink [16] (Fig. 6b,c). For display, the deformed positions are rotated into the laboratory frame by **R**_*y*_(*φ*). The ratio *f*_*w*_*/f*_1_ is reported for each wing as a check of the quasi-static assumption; when it approaches one, as for a wing whose first mode falls near the flapping frequency, a transient analysis is required instead.

Two kinematic measures are extracted at every phase: the tip deflection *u*_*z*_ at the tip node, and the twist at 75 % of the span,

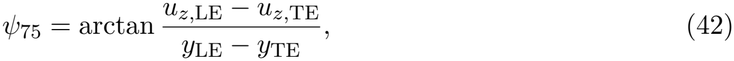

from the leading-edge and trailing-edge nodes at that station.

### 2.10 Stress recovery

Stresses are recovered in LAMMPS as the linear response to the computed displacement. Because **u** contains large rigid rotations of the outer wing even when the strains are small, evaluating the virial in the configuration **x** + **u** would count the second-order stretching that a finite rotation produces in every bond as stress. The per-atom virial stress **S**_*i*_ (stress times volume) of the bonded interactions is therefore evaluated in the configuration **x** +*ϵ***u** with *ϵ* = 10^*−*3^, the reference value 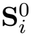 is subtracted and the difference is divided by *ϵ*, which gives the directional derivative of the virial along **u** to first order. Because a few nodes of the triangulation represent very small volumes, dividing by the volume of a single node is ill-conditioned; the stress is therefore averaged over the closed one-ring bond neighbourhood *B*(*i*) of each node, as in patch-based stress recovery:

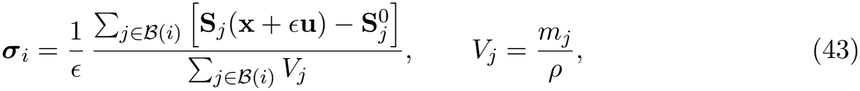

in units of *P*_0_, with tension positive. The equivalent stress is

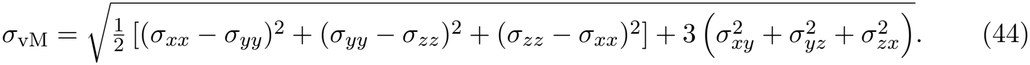

The axial stress in each vein segment *e* = (*i, j*) follows from its linearised strain, the projection of the relative displacement of its end nodes on the unit vector **n**_*e*_^0^ of the reference segment,

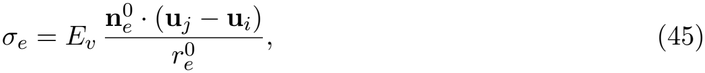

which, unlike the change of length, is unaffected by rigid rotation.

### 2.11 Verification protocol

The reconstruction is verified against a reference matrix **K**_ref_ obtained with the same step *h* but one perturbed node at a time (6*N* force evaluations). The following measures are reported:

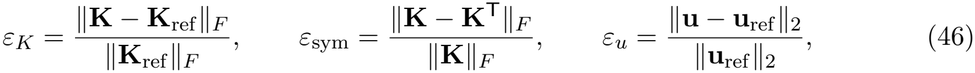

where *ε*_sym_ is evaluated before symmetrisation, together with the relative error of each natural frequency and the modal assurance criterion between reconstructed and reference mode shapes,

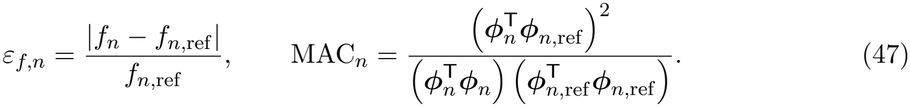

The step is varied over *h ∈ {*10^*−*3^, 10^*−*4^, 10^*−*5^, 10^*−*6^, 10^*−*7^*}* *l*_0_ to separate the truncation error, which decreases as *h*^2^, from round-off error, which grows as 1*/h*. The colour count, the wall-clock time and the memory of the coloured and uncoloured reconstructions are compared for the greedy ordering of Algorithm 1 and for the alternative orderings listed above, and the scaling with *N* is assessed on wings generated with mesh sizes *h*_*m*_ = 0.7, 0.5 and 0.35 *l*_0_ (202, 144 and 101 µm).

### 2.12 Implementation

The geometry generator is written in Python with NumPy, SciPy [30], Shapely and the Triangle library [29]. LAMMPS (version of 22 July 2025) [17] is driven through its Python interface with bond style `harmonic/restrain`, angle styles `harmonic` and `cosine`, dihedral style `harmonic`, and a zero pair style, so that only the bonded interactions act. Each force evaluation scatters the perturbed positions into LAMMPS, runs zero time steps and gathers the forces. The sparse LU factorisation (SuperLU) and the shift-invert eigenvalue solver (ARPACK) are those of SciPy. All analyses of one wing, including the stiffness reconstruction, run on a single processor core in under one minute.

## 3 Results

The results are given for the baseline corrugated wing, for the same wing with resilin joints and for a flat wing with the same veins, membrane and masses (Section 2.2). All three were analysed with the pipeline of Fig. 1; unless stated otherwise, numbers refer to the baseline wing.

### 3.1 Colouring and cost of the reconstruction

The interaction graph of the baseline wing has closed neighbourhoods of up to 22 nodes and conflict degrees of up to 63, which give the bounds 22 *≤C ≤*64 of Section 2.6. Table 1 compares six vertex orderings. All of them produced valid distance-2 colourings, checked by verifying that no two nodes of one class share a neighbour. The three largest-first variants and the natural order of the data file gave *C* = 27; random orders gave 28 to 30 colours. Smallest-last ordering gave *C* = 23 and DSATUR *C* = 24, one and two colours above the lower bound, which reduces the number of force evaluations from 162 to 138 (15 %). Every colouring took less than 0.7 s, so the choice of ordering matters only through the number of force evaluations it implies.

**Table 1.**
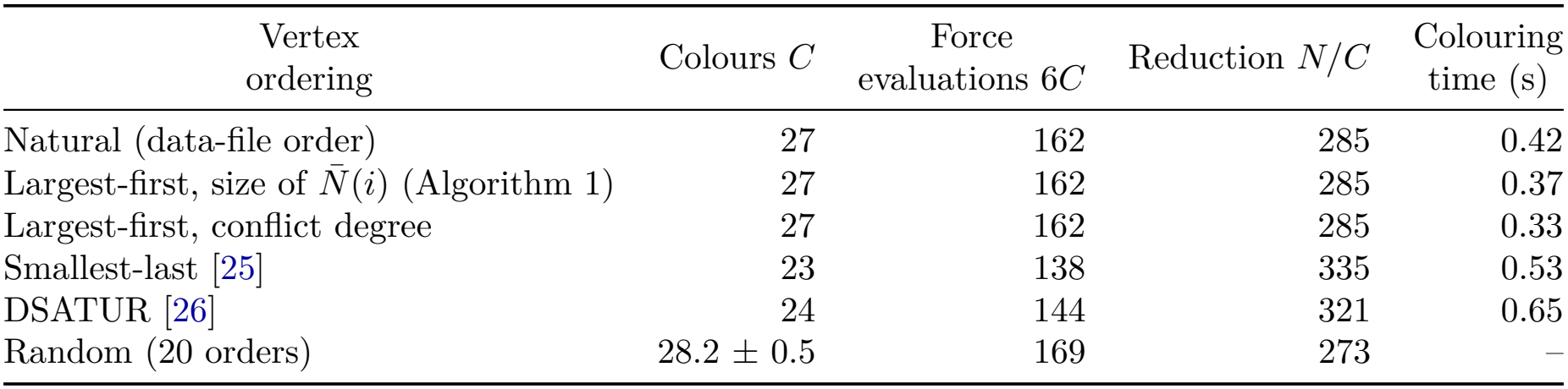
Distance-2 colourings of the interaction graph of the baseline wing (*N* = 7694; bounds 22 *≤C ≤*64). The reduction is the ratio of the uncoloured to the coloured number of force evaluations, 6*N/*6*C* = *N/C*.

| Vertex ordering | Colours *C* | Force evaluations 6*C* | Reduction *N/C* | Colouring time (s) |
|---|---|---|---|---|
| Natural (data-file order) | 27 | 162 | 285 | 0.42 |
| Largest-first, size of *N̄*(*i*) (Algorithm 1) | 27 | 162 | 285 | 0.37 |
| Largest-first, conflict degree | 27 | 162 | 285 | 0.33 |
| Smallest-last [25] | 23 | 138 | 335 | 0.53 |
| DSATUR [26] | 24 | 144 | 321 | 0.65 |
| Random (20 orders) | 28.2 ± 0.5 | 169 | 273 | – |

**Table 2.** Static, modal and flapping response of the three wing designs, and published reference values. Maxima are taken over the 16 phases of the stroke; *ψ*_75_ is the twist at 75 % of the span and p99 the 99th percentile of the nodal von Mises stress.

| Quantity | Corrugated | Corrugated + resilin | Flat | Reference |
|---|---|---|---|---|
| *EI*<sub>span</sub> (10<sup>−6</sup> N m<sup>2</sup>) | 2.19 | 2.19 | 0.163 | – |
| *EI*<sub>chord</sub> (10<sup>−8</sup> N m<sup>2</sup>) | 9.52 | 9.49 | 1.31 | – |
| Λ = *EI*<sub>span</sub>/*EI*<sub>chord</sub> | 23.0 | 23.1 | 12.4 | 10–100 [9] |
| *f*<sub>1</sub>, first bending (Hz) | 127.6 | 127.6 | 31.4 | 154 [16] |
| *f*<sub>2</sub>, first torsion (Hz) | 289.5 | 288.5 | 118.3 | – |
| *f*<sub>*w*</sub>/*f*<sub>1</sub> | 0.25 | 0.25 | 1.03 | 0.21 [16] |
| Maximum tip deflection (mm) | 1.21 | 1.22 | 19.2 | about 1.5 [16] |
| Maximum twist *ψ*<sub>75</sub>, magnitude (°) | 2.61 | 2.60 | 11.6 | about 7 [16] |
| Maximum p99 von Mises stress (MPa) | 1.66 | 1.66 | 2.60 | – |
| Maximum vein axial stress (MPa) | 4.13 | 4.13 | 0.02 | – |

The colour count is set by the local connectivity, not by the size of the lattice. Refining the mesh from *h*_*m*_ = 0.7 *l*_0_ to 0.35 *l*_0_ multiplied the number of nodes and the number of non-zeros of **K** by 3.8, while *C* rose from 27 to 28 (Table 3, Fig. 7c). The number of force evaluations is therefore essentially independent of *N*, and the cost of the reconstruction grows only through the cost of one force evaluation and of the assembly, both linear in *N* : the matrix of the finest wing, with 29,187 nodes and 3.4 million non-zeros, was reconstructed in 26 s on one core, where uncoloured differences would need 175,122 force evaluations instead of 168.

**Table 3.** Effect of mesh refinement on the corrugated wing. Times are for the coloured reconstruction of **K**, including the colouring, on one core. Non-zeros are the entries stored in the reconstructed matrix; for the baseline wing they are slightly fewer than the 905,130 entries of the structural pattern of Section 2.5, because a few entries of the pattern are numerically zero.

| Mesh size *h<sub>m</sub>* (µm) | Nodes *N* | Non-zeros of **K** | *C* | *f*<sub>1</sub> (Hz) | *EI*<sub>span</sub> (10<sup>−6</sup> N m<sup>2</sup>) | Max. tip (mm) | Max. twist *ψ*<sub>75</sub> (°) | Max. p99 *σ*<sub>vM</sub> (MPa) | Time for **K** (s) |
|---|---|---|---|---|---|---|---|---|---|
| 202 | 7,694 | 898,490 | 27 | 127.6 | 2.19 | 1.21 | 2.61 | 1.66 | 3 |
| 144 | 14,445 | 1,696,899 | 28 | 127.8 | 2.19 | 1.22 | 2.58 | 1.86 | 9 |
| 101 | 29,187 | 3,434,063 | 28 | 126.8 | 2.15 | 1.24 | 2.44 | 1.97 | 26 |

**Figure 7.**
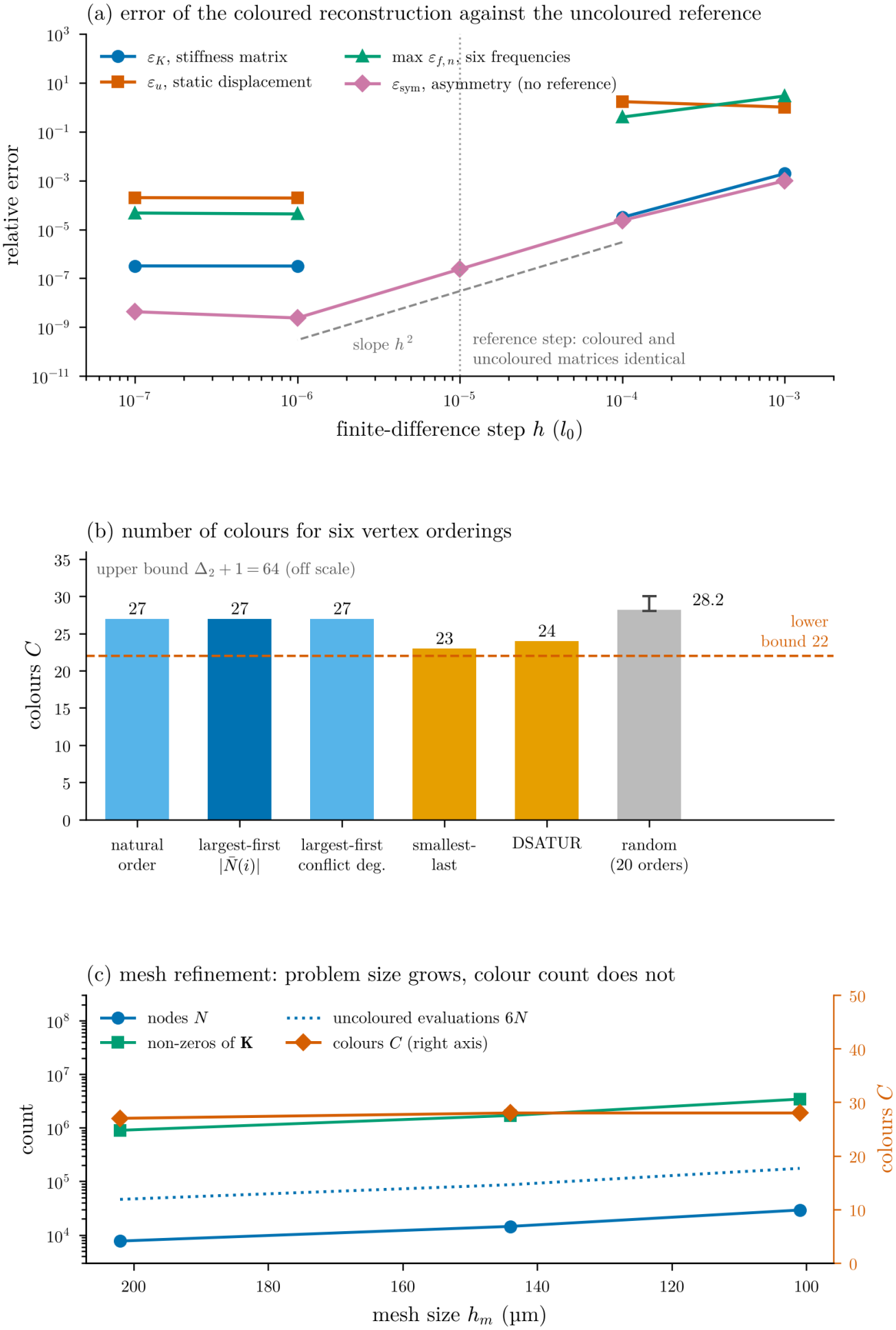
Verification and cost of the coloured reconstruction for the baseline wing. (a) Relative errors of the coloured stiffness matrix, of the static displacement under a tip load and of the six lowest natural frequencies, measured against the uncoloured reference at *h* = 10^*−*5^ *l*_0_, and the asymmetry before symmetrisation, which needs no reference, as functions of the finite-difference step *h*. At *h* = 10^*−*5^ *l*_0_ the coloured and reference matrices are identical, so the referenced errors are zero and not shown; the dashed line has slope *h*^2^. (b) Number of colours for six vertex orderings; the dashed line is the lower bound, and the error bar of the random orders spans 20 orders. (c) Number of nodes, number of non-zeros of **K** (left axis) and number of colours (right axis) for three mesh sizes.

### 3.2 Verification of the reconstruction

The coloured reconstruction was compared with an uncoloured reference matrix built one node and one direction at a time at *h* = 10^*−*5^ *l*_0_, which took 46,164 force evaluations and 680 s, against 162 evaluations and 3 s for the coloured matrix. At the same step the two matrices were identical: every entry agreed to the last bit, so that *ε*_*K*_ = 0 and *ε*_*u*_ = 0, and the six frequencies agreed to within 10^*−*10^, the tolerance of the eigenvalue solver. This is the behaviour expected from the colouring condition of (28): because no node has two perturbed nodes in its closed neighbourhood, the force on every node sees at most one perturbed node, and the arithmetic is the same as in the uncoloured scheme. The colouring therefore adds no error of its own, and the accuracy of the reconstruction is that of the finite-difference step alone.

The step matters a great deal, because the lattice is stiff in stretching and soft in bending (Fig. 7a). The asymmetry of the coloured matrix before symmetrisation, which needs no reference, falls as *h*^2^ from 9.8*×*10^*−*4^ at *h* = 10^*−*3^ *l*_0_ to 2.4*×* 10^*−*9^ at 10^*−*6^ *l*_0_ and rises again to 4.3 *×*10^*−*9^ at 10^*−*7^ *l*_0_, where round-off begins to dominate. Steps of 10^*−*3^ and 10^*−*4^ *l*_0_ give matrix errors of only 1.9 *×*10^*−*3^ and 3.1 *×*10^*−*5^, yet the static displacement under a tip load is wrong by 100 % and 170 %, the first frequency by 290 % and 39 %, and at *h* = 10^*−*3^ *l*_0_ the matrix even has a negative eigenvalue. The truncation error of the stiff axial entries is then larger than the soft bending entries that govern the deflection and the low modes. For *h* = 10^*−*6^ and 10^*−*7^ *l*_0_, the matrices differ from the reference at 10^*−*5^ *l*_0_ by 3.2 *×*10^*−*7^, the displacements by 2*×* 10^*−*4^ and the frequencies by less than 5 *×*10^*−*5^, with modal assurance criteria above 0.999 999 9; these differences are of the size expected from the *h*^2^ truncation error at 10^*−*5^ *l*_0_. All analyses therefore use *h* = 10^*−*5^ *l*_0_.

### 3.3 Stiffness and natural frequencies

Table 2 summarises the static and modal properties of the three wings. The spanwise flexural stiffness of the baseline wing is *EI*_span_ = 2.19 *×*10^*−*6^ N m^2^ and the chordwise stiffness 9.5 *×*10^*−*8^ N m^2^, an anisotropy ratio of Λ= 23, inside the range of 10 to 100 measured across insect wings [9]. The first natural frequency is a spanwise bending mode at 127.6 Hz, 17 % below the 154 Hz of the finite element model of Jongerius and Lentink [16], and 3.95 times the hovering frequency, so that *f*_*w*_*/f*_1_ = 0.25 and the quasi-static assumption holds. The second mode, at 289.5 Hz, is the first torsion mode, and the higher modes up to 1.2 kHz are localised in the outer and posterior parts of the wing, where the veins are thinner (Fig. 8). In all six modes the root region and the leading-edge veins stay almost at rest, and the motion grows towards the tip and the trailing edge.

**Figure 8.**
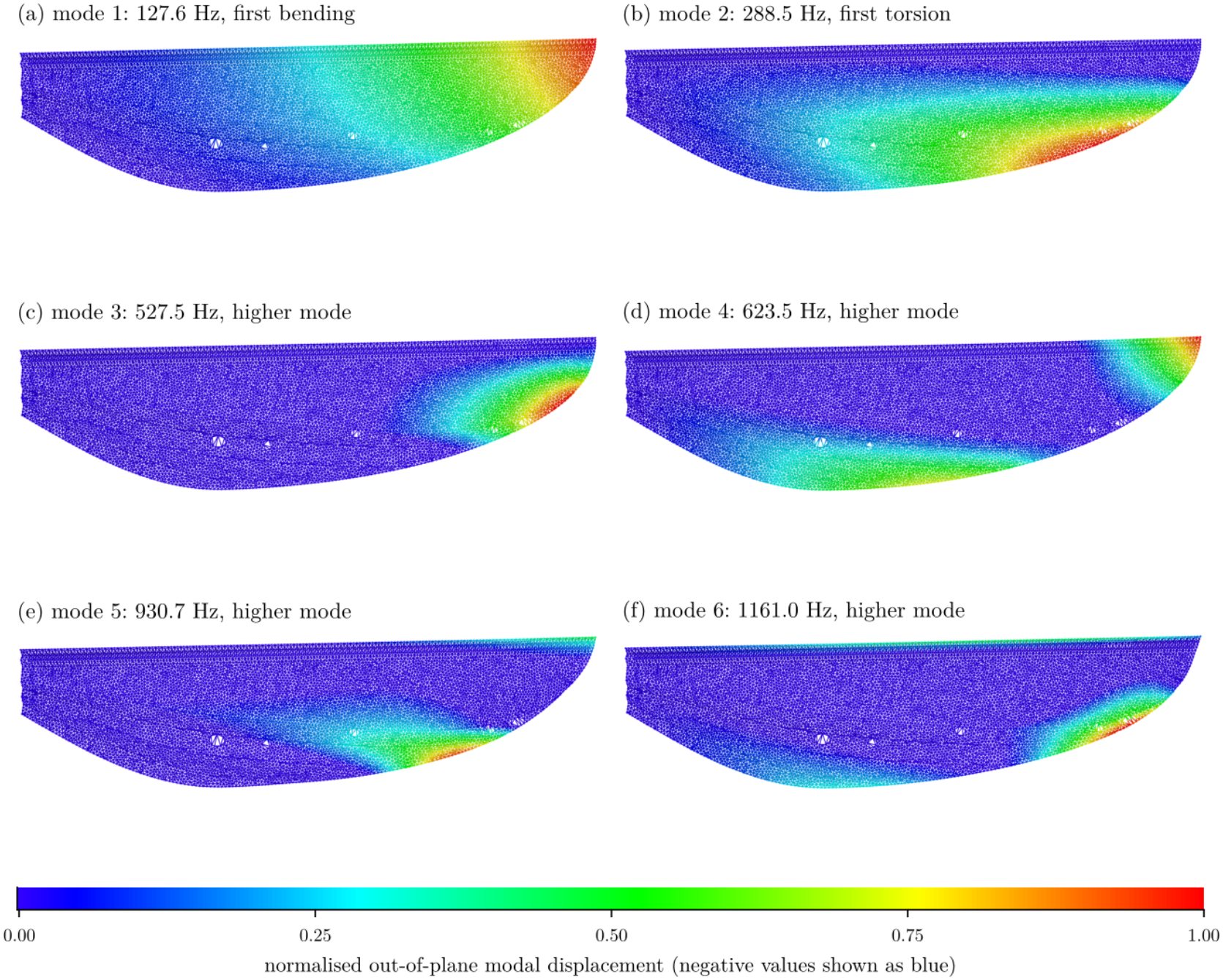
Six lowest vibration modes of the corrugated wing with resilin joints, rendered in OVITO from the LAMMPS mode file. Colour is the out-of-plane modal displacement normalised to a peak magnitude of one. (a) First bending, 127.6 Hz; (b) first torsion, 288.5 Hz; (c)–(f) higher modes localised in the outer and posterior wing. The frequencies of the baseline wing differ by less than 1.3 % (Table 2).

Removing the corrugation changes the wing far more than any other parameter studied. With the same veins and membrane, the flat wing is 13.5 times less stiff in spanwise bending and 7.3 times less stiff in chordwise bending, so that Λ falls from 23 to 12, and its first frequency drops by a factor of 4.1 to 31.4 Hz, just below the flapping frequency (Fig. 9d). The pleated cross-section thus supplies more than nine tenths of the spanwise bending stiffness and is what places the first mode well above the wingbeat.

**Figure 9.**
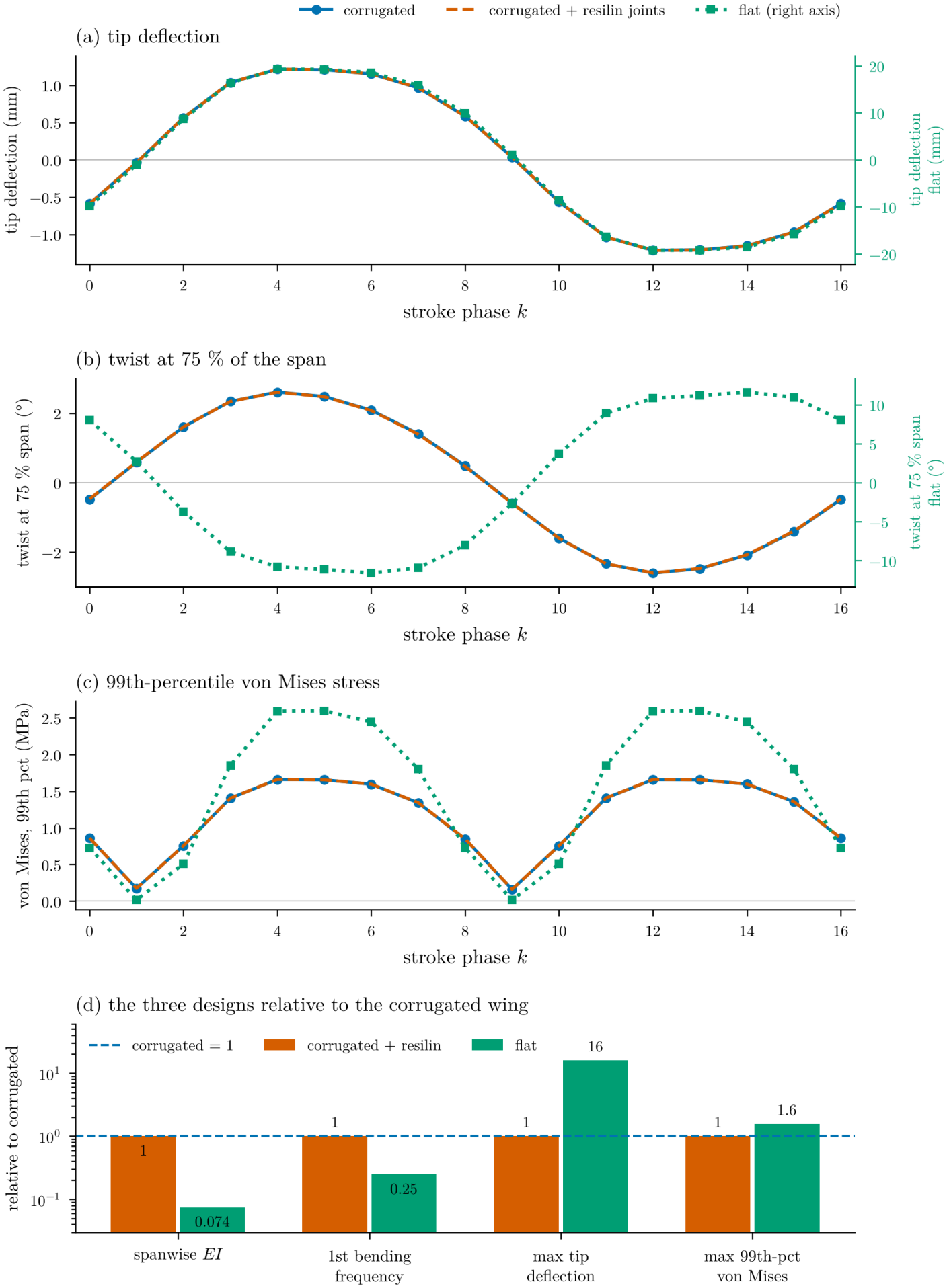
Response of the three wings over one flapping stroke. (a) Tip deflection, (b) twist at 75 % of the span and (c) 99th-percentile von Mises stress at the 16 analysed phases; in (a) and (b) the flat wing is plotted on the right-hand axis, whose range is about ten times larger. The corrugated wing with and without resilin joints cannot be told apart. (d) Spanwise flexural stiffness, first bending frequency, maximum tip deflection and maximum 99th-percentile stress of the resilin and flat variants divided by those of the corrugated wing (logarithmic scale).

### 3.4 Deformation over the stroke

Fig. 9a–c follows the wings through one stroke. Tip deflection and twist of the corrugated wing follow the inertial load: they are largest at the stroke reversals (phases 4 and 12), where the angular acceleration is largest, at 1.21 mm (4.2 % of the span) and 2.6°, and the tip deflection passes through zero shortly after mid-stroke (phases 1 and 9), where the inertial and air loads act in opposite directions and nearly cancel; the twist changes sign slightly earlier. The deflection and twist are in phase, so that the outer wing bends and pitches together at each reversal. The 99th-percentile von Mises stress follows the same pattern, from 0.16 MPa at phases 1 and 9 to 1.66 MPa at the reversals, a tenfold variation over the stroke.

The tip of the flat wing deflects by 19.2 mm, 16 times more, and its twist reaches 11.6° with the opposite sign, so that the outer wing of the flat design pitches the other way at each reversal. A tip deflection of two thirds of the span lies far outside the range of the linear analysis, and with *f*_*w*_*/f*_1_ = 1.03 the flat wing would flap close to resonance, where the quasi-static assumption fails as well. Its numbers in Table 2 therefore show the direction and order of magnitude of the effect of corrugation, not a prediction of the response of a flat wing. The comparison with the finite element model of Jongerius and Lentink [16] is closer for the corrugated wing: the tip deflection of 1.21 mm is 19 % below their value of about 1.5 mm, while the twist of 2.6° is less than half of their 7°. Since the first frequency of the present model is also lower than theirs, the smaller deflection points to differences in the loads, in particular the quasi-steady air load, rather than to a stiffer wing.

### 3.5 Stress distribution

Fig. 10 shows the stresses of the corrugated wing at the stroke reversal. The highest stresses lie at the root and decrease towards the tip (Fig. 10a,c). In spanwise strips 2.9 mm wide, the 95th percentile of the von Mises stress in the longitudinal veins falls from 2.0 MPa at the root to 1.1 MPa at mid-span and 0.75 MPa at 80 % to 90 % of the span; the membrane follows the veins at 70 % to 85 % of their level, from 1.7 MPa at the root to 0.75 MPa at mid-span. The highest nodal values, 2.47 MPa for the von Mises stress and 4.13 MPa for the axial stress in a vein, occur within 2 % of the span from the clamped root. The median stress over the whole wing is only 0.24 MPa, so that the load is carried by a narrow set of members. At mid-stroke (phase 0), when only the air load and the centrifugal load act, the stresses are about half those at the reversal along the whole span (Fig. 10c).

**Figure 10.**
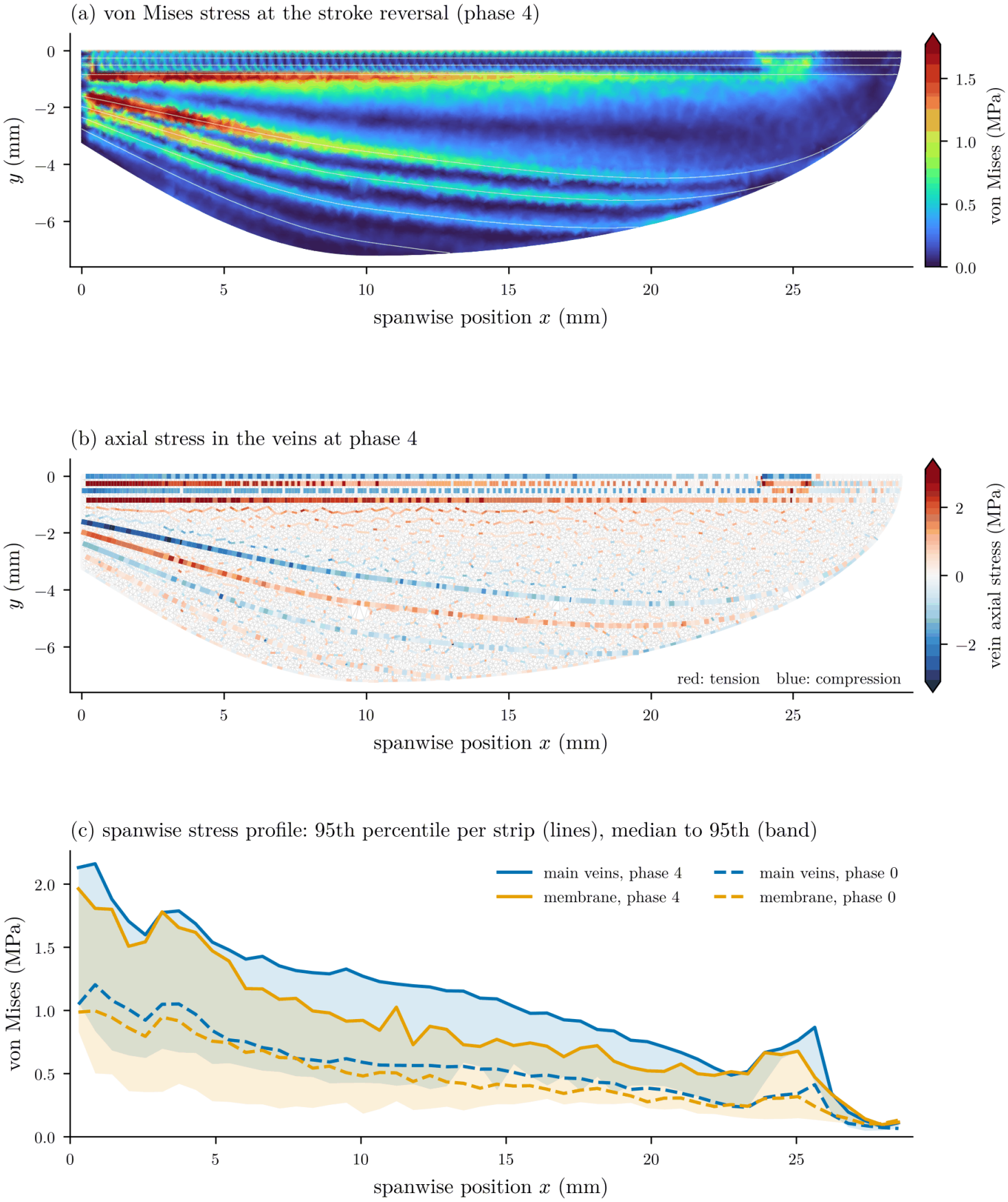
Stresses in the corrugated wing at the stroke reversal (phase 4), recovered as the linear response to the computed displacement. (a) Nodal von Mises stress, patch-averaged over each node and its bonded neighbours; white lines are the longitudinal veins. (b) Axial stress in the vein segments (red: tension, blue: compression); membrane edges are grey. (c) Spanwise profiles of the nodal von Mises stress in strips 0.58 mm wide: 95th percentile (lines) and median to 95th percentile (band) for nodes of the longitudinal veins and of the membrane, at phase 4 and at mid-stroke (phase 0).

The axial stresses in the longitudinal veins have a clear pattern (Fig. 10b). Over the inner half of the span, the veins on the ridges of the corrugation are in compression and those in the valleys in tension, with mean axial stresses between *−*2.7 and *−*1.0 MPa on the ridges and between 0.4 and 2.9 MPa in the valleys at phase 4; in all but the last valley vein, 97 % to 100 % of the segments have the sign of their row (81 % in the last). At the opposite reversal (phase 12) the signs swap. The pleated wing thus bends as a deep beam whose ridge and valley veins act as its flanges, with the membrane and cross veins between them. The largest axial stress, 4.13 MPa, corresponds to an axial strain of 0.07 %.

### 3.6 Effect of resilin joints

Reducing the axial and bending stiffness of the cross-vein ends that meet valley veins by the factor *ρ*_*r*_ = 0.02 (Section 2.2) changed every global quantity by less than 1.3 % (Table 2, Fig. 9). The stiffnesses fell by 0.1 % (spanwise) and 0.4 % (chordwise), the first frequency did not change at the precision reported, and the higher frequencies fell by 0.1 % to 1.3 %, most for the sixth mode. Over the stroke, the tip deflection, the twist and the 99th-percentile stress differed by less than 0.2 %. The stress fields of the resilin wing, rendered in OVITO directly from the LAMMPS output, are shown over the stroke in Fig. 11 and Fig. 12. They have the same structure as those of the baseline wing in Fig. 10: at mid-stroke (phases 0 and 8) the stresses are about half of those at the reversals, at the reversals (phases 4 and 12) they are concentrated along the longitudinal veins near the root and fade towards the tip, and the axial stresses in ridge and valley veins have opposite signs that swap between the two reversals. No stress concentration is visible at the softened joints at the scale of these maps.

**Figure 11.**
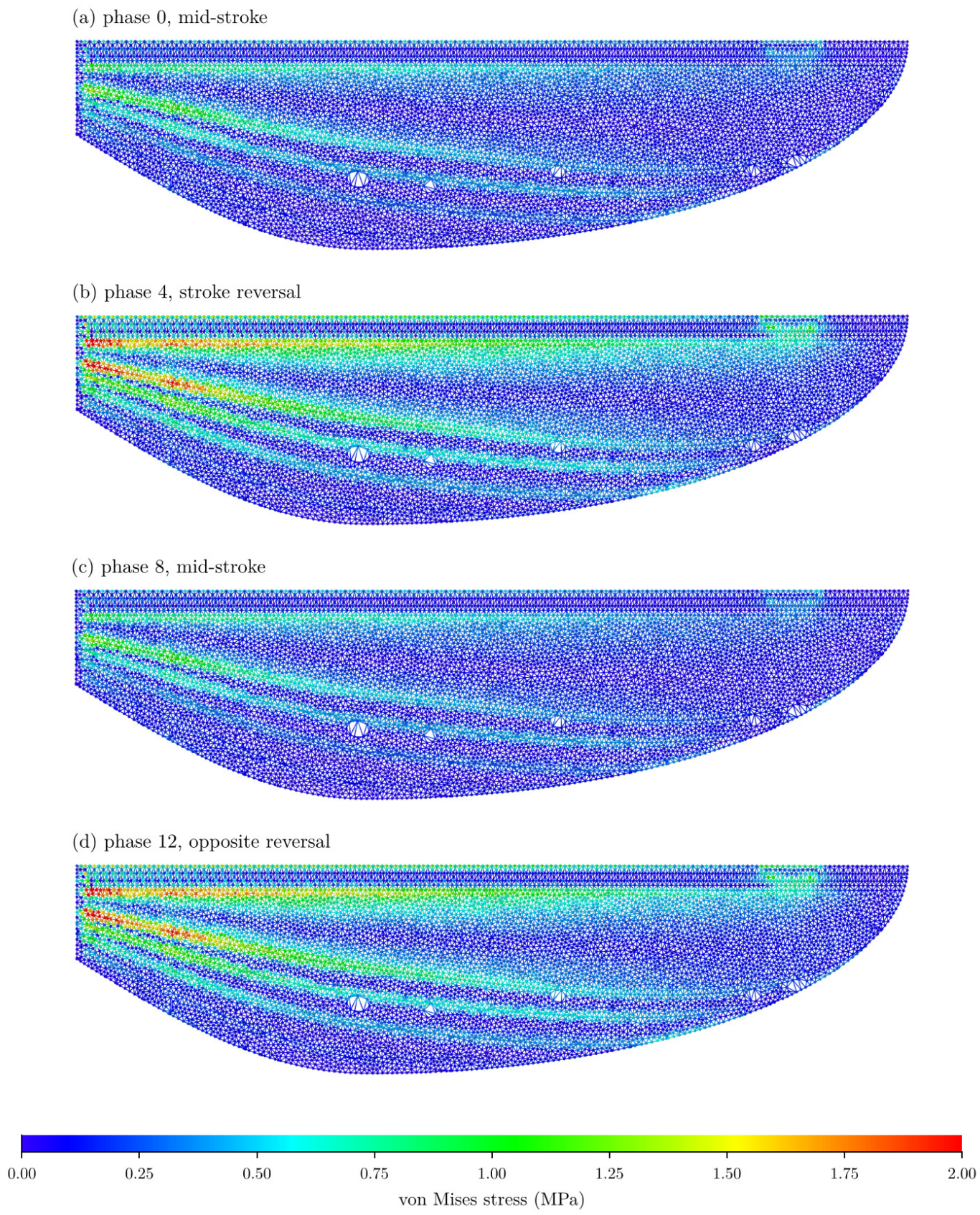
Von Mises stress in the corrugated wing with resilin joints over the stroke, rendered in OVITO (top view, Rainbow colour map from 0 to 2 MPa; nodes and bonds of the lattice). (a) Phase 0, mid-stroke; (b) phase 4, stroke reversal; (c) phase 8, mid-stroke; (d) phase 12, opposite reversal. Leading edge at the top, root on the left.

**Figure 12.**
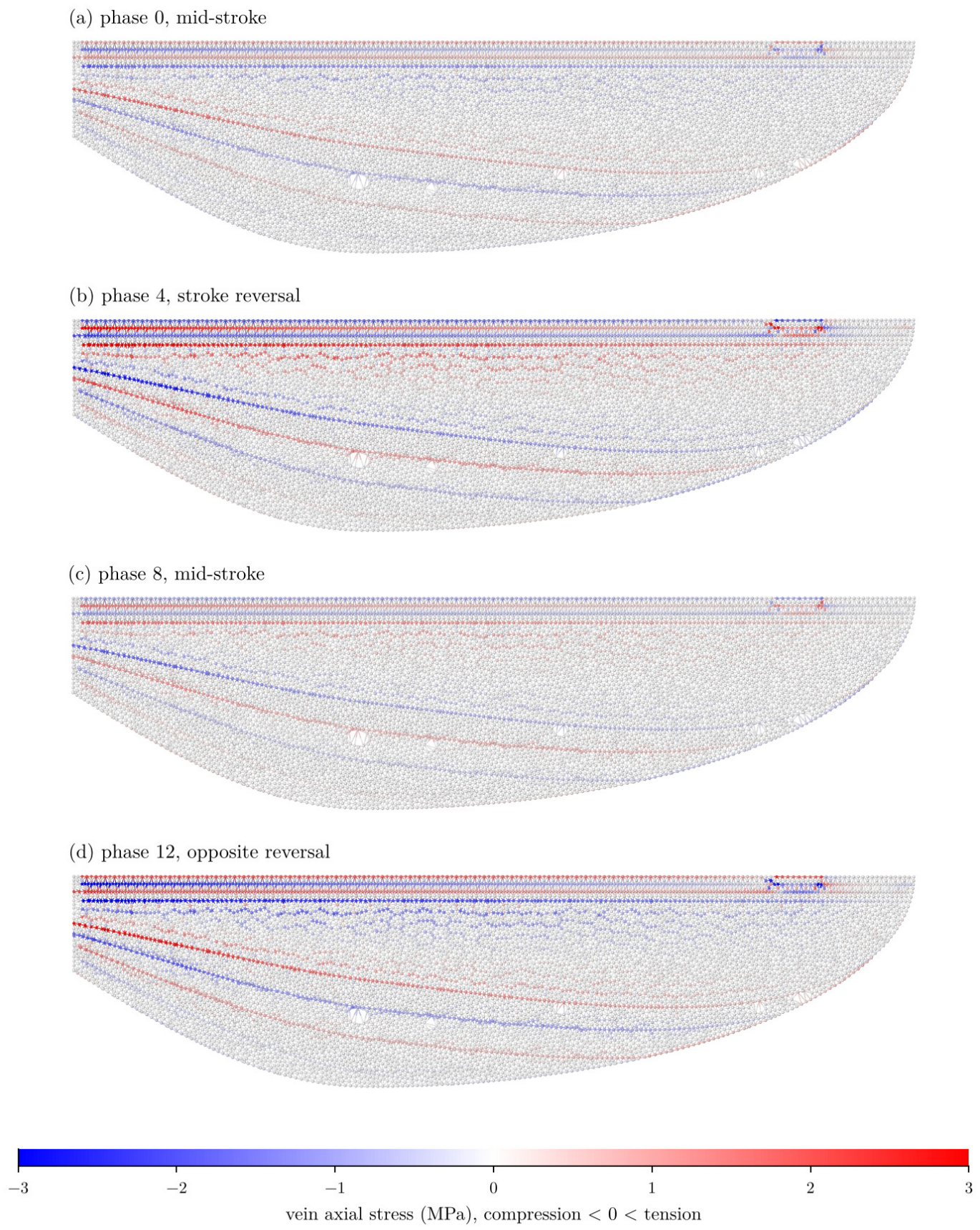
Axial stress in the veins of the corrugated wing with resilin joints over the stroke, rendered in OVITO (top view, blue–white–red colour map from *−* 3 MPa, compression, to +3 MPa, tension; membrane nodes carry no axial stress and appear white). (a) Phase 0; (b) phase 4; (c) phase 8; (d) phase 12. The signs of the ridge and valley veins swap between the two reversals (b, d).

### 3.7 Mesh refinement

Table 3 gives the results for three mesh sizes. Between the baseline mesh and the finest mesh, with 3.8 times more nodes, the first frequency changed by 0.6 %, the spanwise stiffness by 2.2 %, the maximum tip deflection by 1.7 % and the maximum twist by 6.5 %. The global response is therefore converged at the baseline mesh to within a few per cent. The 99th-percentile stress rose by 19 %, from 1.66 to 1.97 MPa, and is not converged: the highest stresses lie at the clamped root, where a fully fixed boundary concentrates stress and where finer patches resolve higher local values.

## 4 Discussion

### 4.1 Graph structure and the cost of the stiffness matrix

The hypergraph view makes the cost of the Hessian a property of the lattice architecture. Every interaction order adds a clique to the interaction graph, and the closed neighbourhood of a node, which fixes both a block row of **K** and the conflicts of the colouring, is set by how many bonds, angles and dihedrals meet at that node. The dihedrals, the most numerous hyperedges of the wing, extend each neighbourhood beyond the bonded one-ring to the opposite vertices of the adjacent triangles. Because these local quantities do not change when the mesh is refined, the colour count stayed at 27 to 28 while *N* grew almost fourfold, and the reconstruction needed 162 to 168 force evaluations in every case. The same argument applies to any lattice with bounded connectivity, and it means that the coloured reconstruction scales with *N* like a single assembly of the stiffness matrix.

The method uses LAMMPS only as a force engine. No Hessian of any interaction style has to be derived or coded, so that the same procedure applies unchanged to other bond, angle and dihedral styles, to tabulated potentials or to a combination of them, and the stiffness matrix always matches the forces of the potential actually used in the simulation. The price is the finite-difference error, which the step sweep of Fig. 7a bounds. Two refinements are possible. Exploiting the symmetry of **K** through star or acyclic colourings [23, 24] would need fewer colours than the distance-2 colouring, at the cost of a substitution step in the recovery, and a better ordering already gives 23 instead of 27 colours (Table 1). For a lattice that is analysed only once, however, the reconstruction already takes seconds to tens of seconds on one core (Table 3).

### 4.2 Corrugation as the main source of stiffness

The comparison of the corrugated and flat wings isolates the contribution of the cross-sectional geometry. With identical members, the pleated section supplies more than nine tenths of the spanwise bending stiffness and raises the first frequency by a factor of four, from about the wingbeat frequency to about four times it. This supports the interpretation of the dragonfly wing as a folded plate in which the pleats act as deep girders [8]: the opposite signs of the axial stresses on ridges and valleys show that the longitudinal veins carry bending as the flanges of such a girder, at a lever arm set by the corrugation depth rather than by the vein diameter. The same mechanism explains why the spanwise to chordwise stiffness ratio of the corrugated wing lies inside the measured range of insect wings [9], whereas that of the flat wing lies near the bottom of the range. The flat wing is also an example of a design for which the quasi-static analysis is invalid, because its first mode falls at the wingbeat frequency; the ratio *f*_*w*_*/f*_1_ reported by the pipeline flags such cases automatically.

### 4.3 Stress distribution

The stresses are highest at the root and decrease towards the tip, along the veins as well as in the membrane, which mirrors the decrease of flexural stiffness from base to tip measured in insect wings [7]: the bending moment falls towards the tip, and so do the vein sizes and the stiffness. The longitudinal veins carry the highest stresses everywhere, and the cross veins and the membrane carry lower stresses. At the strain level of the flapping loads (below 0.1 %), the stresses are small compared with the moduli of the cuticle, which supports the use of a linear analysis for these loads.

### 4.4 Role of the resilin joints

The resilin joints changed the global response by about 1 %. In the linear analysis, the longitudinal veins and the corrugated section carry the loads of flapping, and the stiffness of the cross-vein ends matters only where the cross veins themselves are loaded, which is a local effect. This agrees with the view that the resilin-containing joints of dragonfly wings serve mainly to let the wing deform locally and to avoid failure under large or accidental loads [11, 12, 14], rather than to set its stiffness in normal flight. Effects of this kind, which involve large deformations, contact or fracture, are outside the scope of the present linear model.

### 4.5 Limitations

The analysis is linear and quasi-static, and the air load is a quasi-steady normal force with a constant coefficient, without unsteady aerodynamics or fluid–structure interaction. The membrane is represented by a triangulated spring network, whose effective Poisson’s ratio is 1/3 rather than the 0.49 of the cuticle, and whose bending stiffness is set by the factor *β*; the corrugation is idealised as one ridge or valley per longitudinal vein, and the model has fewer longitudinal veins than a real wing. These simplifications are the likely reasons for the remaining differences from the finite element model of Jongerius and Lentink [16], above all the twist of 2.6° against about 7°, which depends on the chordwise distribution of the air load and on the torsional stiffness of the outer wing, where the model is coarser. The peak stresses at the clamped root depend on the mesh and should be read as indicative; the stresses away from the root, and the global stiffness, frequencies and deflections, are converged to within a few per cent.

## 5 Conclusions

A dragonfly-forewing lattice was represented as a hypergraph whose bonds, angles and dihedrals are hyperedges of order two, three and four, and its stiffness matrix was reconstructed from LAMMPS forces by coloured finite differences. The main findings are the following.

1. The clique expansion of the hypergraph fixes the block-sparsity of the stiffness matrix, and a distance-2 colouring of the resulting interaction graph gives groups of nodes that can be perturbed together. For the baseline wing of 7694 nodes, 27 colours, or 162 force evaluations, replace 46,164, and the smallest-last ordering lowers this to 23 colours, one above the lower bound.
2. The coloured matrix is identical, entry by entry, to the matrix obtained by perturbing one node at a time with the same step, so the colouring adds no error. The accuracy is set by the finite-difference step alone, and because the lattice is about six orders of magnitude stiffer in stretching than in bending, the step must be small: *h* = 10^*−*5^ *l*_0_ gives frequencies accurate to better than 10^*−*4^, whereas *h* = 10^*−*3^ *l*_0_ gives a matrix with a negative eigenvalue.
3. The number of colours depends on the local connectivity and not on the size of the lattice: it rose from 27 to 28 while the number of nodes grew 3.8-fold, so the cost of the reconstruction grows only with the cost of one force evaluation.
4. The corrugated model wing has a spanwise-to-chordwise stiffness ratio of 23, within the range measured for insect wings, a first bending frequency of 127.6 Hz, about four times the wingbeat frequency, and a tip deflection of 1.21 mm at the stroke reversal, 19 % below that of a published finite element model of the same species. The predicted twist of 2.6° is lower than that model’s 7°.
5. Corrugation supplies more than nine tenths of the spanwise bending stiffness: without it, the same veins and membrane give a 13.5 times more compliant wing whose first mode falls at the wingbeat frequency. The stresses are highest at the root and decrease towards the tip, and the opposite signs of the axial stresses in ridge and valley veins show that the pleated wing bends as a deep folded beam.
6. Softening the cross-vein joints with resilin changes the global stiffness, frequencies and flapping response by about 1 % or less, consistent with a mainly local role of these joints.

Because LAMMPS is used only as a force engine, the procedure applies unchanged to other bonded lattices and interaction styles. Natural extensions are colourings that exploit the symmetry of the stiffness matrix, a nonlinear or transient analysis that reuses the reconstructed matrix as a tangent stiffness, coupling with unsteady aerodynamics to capture the twist of the wing in flight, and breakable bonds to study how the vein network and the resilin joints affect damage.

